# OpenSkeleton: An Open, Sex-Specific Full-Body Skeletal dataset for Statistical Shape Modeling

**DOI:** 10.64898/2026.11.30.770165

**Authors:** Kate Duquesne, Veerle Segers, Thibau Destryker, Emmanuel Audenaert

## Abstract

Statistical shape models (SSMs) are widely used to represent anatomical variability in biomechanics and medical image analysis. Despite increasing interest in multi-bone and full-body models, no openly available dataset provides anatomically corresponding meshes of the full human skeleton. Here, we present an open, sex-specific full-body skeletal dataset designed for the development and benchmarking of skeletal SSMs. Computed Tomography (CT) data from 102 subjects (51 females, 51 males) of the New Mexico Decedent Image Database (NMDID) were segmented and registered to establish anatomical correspondence across 182 distinct skeletal structures. The dataset was evaluated based on registration accuracy and the performance of individual bone SSMs, constructed for the combined, female, and male cohorts, in terms of accuracy (in-sample error), generalization (out-of-sample error), and compactness. Full-body SSMs were additionally constructed to demonstrate the applicability of the dataset. Mean registration errors were below 1.39 mm for all structures. Across the combined male-female individual bone SSMs, the ranges of mean accuracy errors were 0.07-1.53 mm, 0.02-1.10 mm, and 0.02-0.77 mm when retaining 80%, 90%, and 95% of the total variance, respectively. Corresponding mean generalization errors ranged from 0.07-2.03 mm, 0.01-1.83 mm, and 0.01-1.68 mm. Across individual structures, 1-26, 2-39, and 2-54 principal components were required to capture 80%, 90%, and 95% of the variance, respectively. The resulting dataset provides anatomically corresponding full-body skeletal meshes, offering an open resource for developing and benchmarking (full-body) skeletal SSMs and subject-specific anatomical models.

## 1. Introduction

Statistical shape models (SSMs) have become an important tool in biomechanics and medical image analysis, enabling the quantitative characterization of anatomical morphology and its variability across populations. They support a wide range of applications, including such as patient-specific modelling, disease diagnosis and longitudinal monitoring, surgical planning, anatomical reconstruction and segmentation from sparse data, implant design, musculoskeletal modelling, digital twins, biometric identification, studies of genetic and age-related anatomical variation, and educational tools for understanding anatomical variability (Baird et al., 2018; Brunton et al., 2014; Heimann & Meinzer, 2009; Johnson & Pawliuk, 2021; Matthews et al., 2021; Melinska et al., 2017; Plessers et al., 2018; Sarkalkan et al., 2014).

While many SSMs have been developed for individual bones, increasing attention has been directed towards modelling multi-bone structures (Clogenson et al., 2015; Duquesne et al., 2026; Grant et al., 2020; Keast et al., 2023; Melinska et al., 2015; Munyebvu et al., 2024; Van Houtte et al., 2021). Such models capture not only variation in individual bone morphology, but also (co) variation in the spatial and morphological relationships between anatomical structures. Multi-bone SSMs have been reported for several anatomical regions, including the lower limb, foot and ankle, hand, and spine (Audenaert, Van Houcke, et al., 2019; Carman et al., 2022; Duquesne et al., 2026; Munyebvu et al., 2024). Recently, Shetty et al. presented the Bones, Organs and Skin Shape (BOSS) model, which extended the statistical modelling to the entire human body by jointly representing the skeleton, internal organs and skin (Shetty et al., 2023). Such an extension enables the analyses of morphological relationships across anatomical regions and provide a more comprehensive representation of skeletal variation. Nevertheless, the BOSS model is not openly available, limiting its use and reproducibility by other researchers.

Despite these recent advances, to the best of our knowledge, no openly available dataset currently provides anatomically corresponding meshes spanning the full human skeleton. Existing models are typically limited to specific anatomical regions, combine the skeleton with other anatomical structures, or do not provide an openly accessible dataset specifically intended for constructing full-body skeletal statistical shape models. In conclusion, there is currently no open, sex-specific dataset that enables the development and benchmarking of full-body skeletal SSMs.

Here, we present an open, sex-specific full-body skeletal dataset specifically designed for statistical shape modelling. The dataset consists of anatomically corresponding meshes of the complete human skeleton. To demonstrate its suitability for statistical shape modelling, we constructed sex-specific statistical shape models for the individual bones from the dataset. By making these data publicly available, we aim to facilitate the development of subject-specific anatomical models, musculoskeletal modelling frameworks, and future methodological advances in biomechanics and medical image analysis. Further, as the source Computed Tomography (CT) images from the New Mexico Decedent Image Database (NMDID) are publicly available online, the presented skeletal meshes can also be linked to the underlying imaging data, enabling their combination with the original CT scans for further analyses.

## 2. Methods

### 2.1. Data description and pre-processing

#### 2.1.1 Data collection

Data from 250 subjects identified as White, were obtained from the NMDID. Subjects younger than 18 years or with causes of death or pathological conditions potentially affecting skeletal morphology, such as gunshot injuries, road traffic accidents, or osteoarthritis, were excluded. These 250 cases were screened for the presence of rings, implants, and screws, as well as incomplete anatomical coverage due to structures falling partially outside the field of view. After these exclusions, 102 subjects remained for further analysis. The images have an in-plane pixel size of 0.89 mm and a slice thickness of 3 mm. The data comprise three imaging volumes:

- LEXT, covering the lower extremities and typically extending to the mid-femur
- TORSO, acquired in the same coordinate system as LEXT, extending from the mid-femur to the scapula with the arms positioned overhead
- UEXT, acquired in a different coordinate system from LEXT and TORSO, with the arms crossed and typically extending from the mid-abdomen to the head.

#### 2.1.2 Segmentation

Initially, five complete skeletons were segmented using TotalSegmentator (Wasserthal et al., 2023). The resulting meshes were separated into individual bones and manually refined. An iterative workflow combining nnU-Net training and manual refinement was then used to segment 182 individual bones across the selected subjects (Isensee et al., 2021).

### 2.2 Obtaining anatomical correspondence

To establish anatomical correspondence across subjects, a template mesh was defined for each bone. To ensure consistent mesh topology and vertex correspondence across anatomically equivalent structures, a single common template mesh was used for all bones belonging to the same anatomical group. This consistent vertex correspondence enables anatomical landmarks to be defined on one structure and directly transferred to all anatomically equivalent structures. Specifically, one common template was used for C3-C7, one for T1-T12, one for L1-L5, and one for all ribs. Similarly, all metacarpals and all metatarsals shared a single common template, all proximal phalanges and all middle phalanges shared a single common template, and all distal phalanges shared a single common template. Consequently, bones within each of these groups have identical mesh topology and vertex correspondence. The templates were generated with a mean edge length of 1.5 mm. These mesh resolutions were chosen to balance anatomical detail with computational efficiency and are consistent with previous work (Audenaert, Van Houcke, et al., 2019; Munyebvu et al., 2024). The number of vertices and the resulting mean and standard deviation of the edge lengths of the mean shapes obtained from the linear statistical shape models are reported in the Appendix A.

The individual bone meshes were subsequently registered to their corresponding template using an iterative registration framework combining statistical shape model fitting, non-rigid registration and, Bayesian Coherent Point Drift (Audenaert, Van Houcke, et al., 2019; Hirose, 2021).

### 2.3 Reconstruction of the Complete Skeleton

Since the UEXT images were acquired in a different coordinate system from LEXT and TORSO, the UEXT bones were repositioned to the common coordinate system of the other imaging volumes. The registered UEXT meshes were rigidly aligned to the TORSO meshes using the overlapping vertebrae. The transformation was estimated using a Procrustes alignment of the first two overlapping vertebrae and subsequently applied to all registered UEXT structures. The resulting transformation reoriented and translated the UEXT meshes without scaling. For structures that were only partially captured in the UEXT volume, the corresponding complete structures from the TORSO volume were used instead. For example, if ribs 10–12 were only partially visible in UEXT, these structures were retained from the TORSO acquisition.

### 2.4 Evaluation Metrics

#### 2.4.1 Registration accuracy

Registration accuracy was quantified by calculating the Root Mean Square Error (RMSE) between the segmented bone surface and the corresponding registered bone. The registration accuracy was calculated separately for each structure and case. For each vertex of the registered mesh, the Euclidean distance to its nearest neighbor on the dense segmented surface was calculated. The RMSE was then computed as

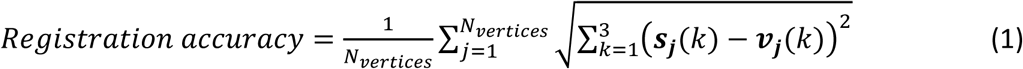

With *N_vertices_* ∈ ℝ the number of vertices of the registered structure, ***s_j_*** ∈ ℝ^1×3^ a vertex of the registered structure and ***v_j_*** ∈ ℝ^1×3^ the nearest neighbor on the segmented surface of the corresponding bone.

#### 2.4.2 Statistical shape model evaluation

Following registration, separate linear Statistical Shape Models (SSMs) were constructed for each individual bone, as well as for the complete skeleton (Cootes et al., 1995; Cootes & Taylor, 1992). Prior to SSM construction, global scaling was removed from the registered shapes to prevent overall size from dominating the first principal component. In a linear SSM, each shape is represented as a combination of the mean shape and a set of principal components:

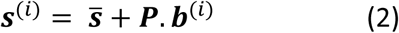

With ***s***^(*i*)^ ∈ ℝ^(3.*N*^*_vertices_*^×1)^ a shape from the data set, *s̅* ∈ ℝ^(3.*N*^*_vertices_*^×1)^ the mean shape from the data set, ***P*** ∈ ℝ^(3.*N*^*_vertices_*^×(*N*−1))^ the principal modes of variation, ***b***^(*i*)^ ∈ ℝ^(*N*−1)^ the coefficient vector, *N* ∈ ℝ the number of shapes in the dataset.

Models were generated for three datasets: males only, females only, and the combined male and female population. For each model, performance was evaluated in terms of accuracy, generalization, and compactness, using models retaining 80%, 90%, and 95% of the total variance.

Accuracy was evaluated as the in-sample reconstruction error. For each shape ***s***^(***i***)^, the corresponding reconstructed shape was calculated as:

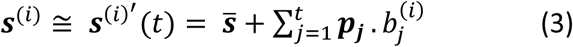

With ***s***^(*i*)′^(*t*) ∈ ℝ^(3.*N*^*_vertices_*^×1)^ the approximation of ***s***^(*i*)^ using only the first *t* ∈ ℝ principal components. The accuracy error for a given shape ***s***^(*i*)^ is then calculated as RMSE between the registered and the approximated surface.

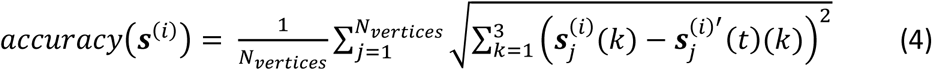

Generalization was evaluated as the out-of-sample error using a leave-one-out procedure. In each iteration, one subject was excluded from the model construction and treated as an unseen case. The SSM was subsequently fitted to the excluded bone by computing its corresponding weight vector as:

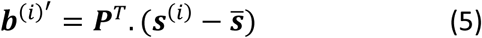

With ***b***^(*i*)′^ ∈ ℝ^(*N*−1)^ the estimated weight vector. The unseen bone was then reconstructed using the resulting weight vector and Equation (3). The generalization error was quantified as the RMSE between the reconstructed bone and its corresponding original shape.

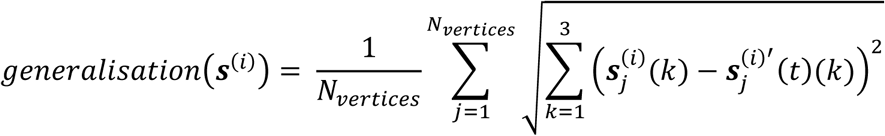

Finally, compactness was quantified as the cumulative proportion of the total shape variance explained by the retained principal components.

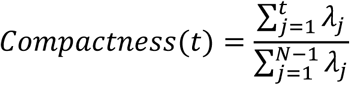

With *λ_j_* the *j*th eigenvalue. For a fixed number of principal components, a higher cumulative explained variance indicates that fewer principal components are required to capture the same proportion of the population variance. In this study, compactness was assessed by determining the number of principal components required to explain 80%, 90%, and 95% of the total variance.

## 3. Results

### 3.1 Demographics

The dataset comprised 102 cases, including 51 females and 51 males. Mean age was 44.2 ± 12.3 years, with females and males averaging 40.2 ± 10.7 and 48.3 ± 12.4 years, respectively. Mean body height and weight were 169.4 ± 10.5 cm and 79.6 ± 20.6 kg, respectively, with females averaging 162.2 ± 6.6 cm and 71.5 ± 16.0 kg, and males averaging 176.8 ± 8.4 cm and 87.8 ± 21.6 kg. Five representative subjects are shown in Figure 1. The resulting dataset, referred to as OpenSkeleton, is openly available through its dedicated repository (10.5281/zenodo.22833546).

**Figure 1:**
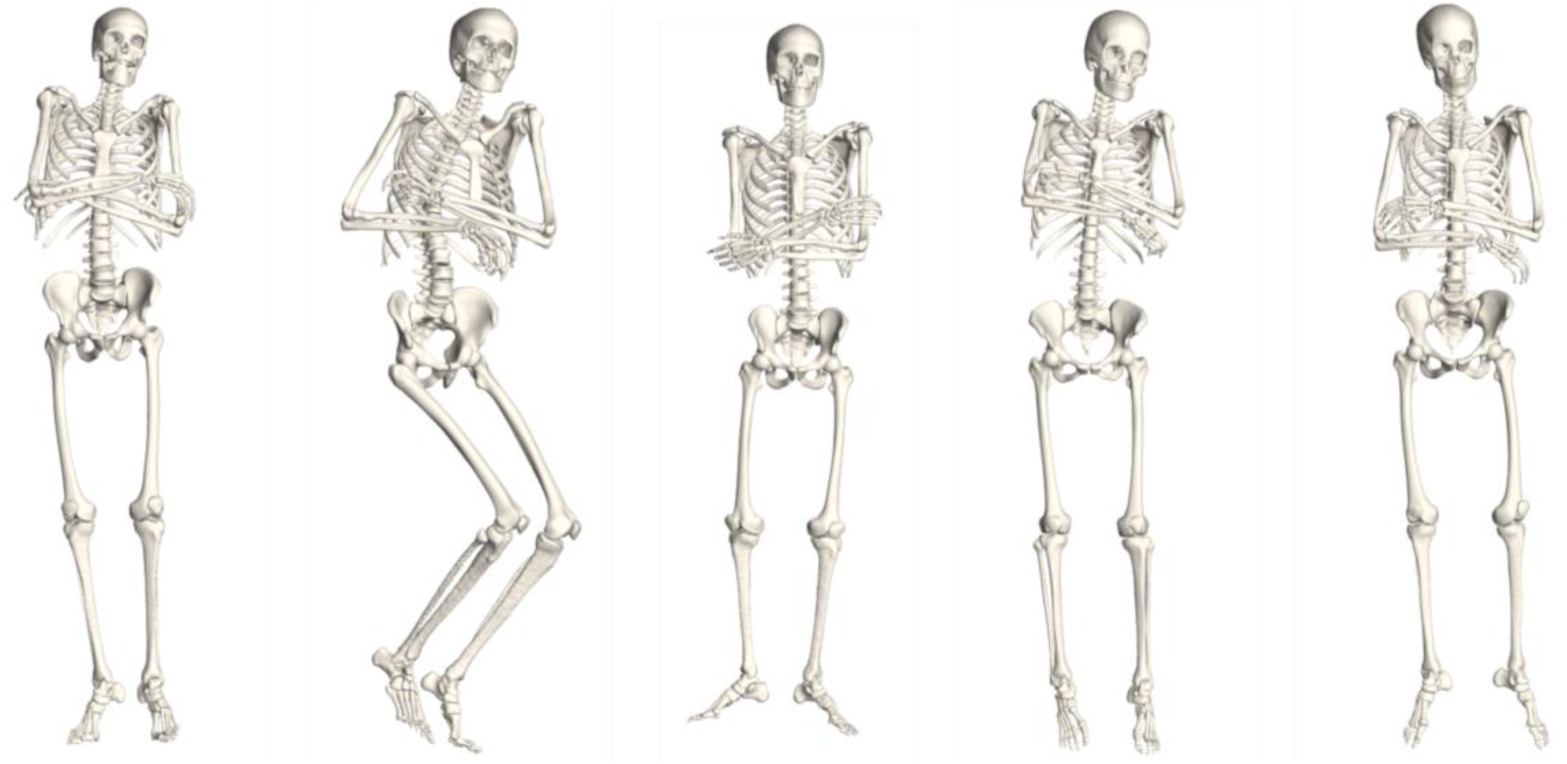
Five representative subjects from the NMDID dataset.

### 3.2 Registration accuracy

The mean registration accuracy over all structures and cases ranged from 0.38 mm at the left pisiform to 1.39mm at the skull. An overview of the mean registration accuracies are given in Figure 2.

**Figure 2:**
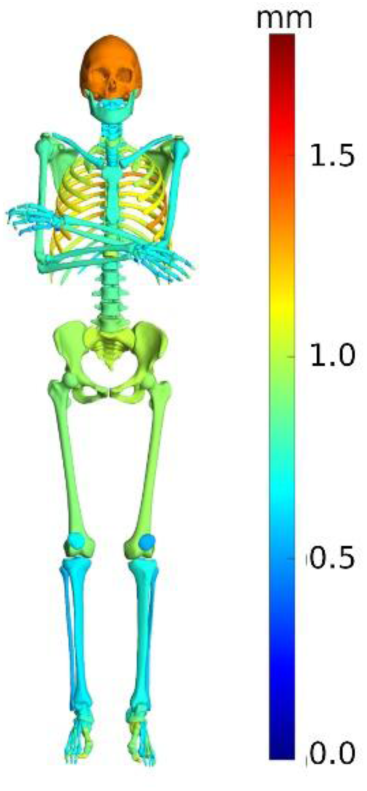
Mean registration accuracy per bone.

### 3.3 Model evaluation

#### 3.3.1 Accuracy Individual-bone SSMs

Figure 3 depicts the mean accuracy errors for individual bone SSMs retaining 80%, 90% and 95% of the variance for the combined male-female SSM, male SSM and female SSM. A complete overview of the mean and standard deviation of the accuracy error for each structure is provided in Appendix B.

**Figure 3:**
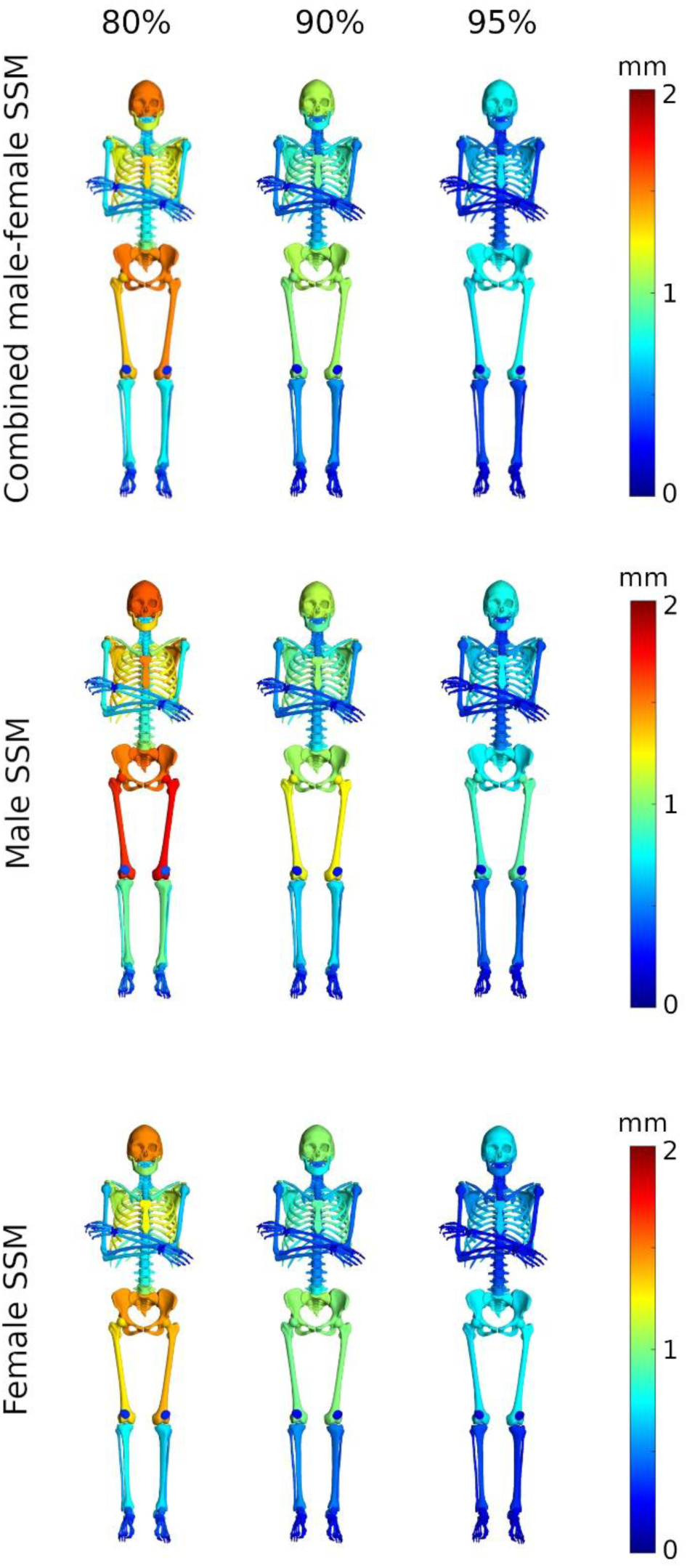
Mean accuracy errors for individual bone SSMs retaining 80%, 90% and 95% of the variance for the combined male-female SSM, male SSM and female SSM.

For the combined male-female SSMs, mean accuracy errors ranged from 0.07 to 1.53 mm, 0.02 to 1.09 mm, and 0.02 to 0.77 mm for models retaining 80%, 90%, and 95% of the variance, respectively. The lowest mean errors occurred in the hand and foot, with the minimum observed for left fifth middle phalanx of the foot at 80% and right second distal phalanx of the hand at 90% and 95%. The highest mean errors were observed for the right pelvis, head and left femur, respectively.

The sex-specific models showed similar ranges, with the lowest errors occurring in the hand and foot and the highest mean errors in the larger skeletal structures, including the femur, head, and sacrum. For the male model, maximum mean errors were 1.78, 1.26, and 0.91 mm, while for the female model they were 1.49, 1.06, and 0.73 mm for 80%, 90%, and 95% variance, respectively.

##### Full-body skeleton SSM

Mean accuracy errors decreased with increasing retained variance, from 13.86 mm at 80% to 9.81 mm at 90% and 6.97 mm at 95% for the combined male-female SSM. For the male-only SSM, errors decreased from 14.58 mm at 80% to 7.82 mm at 95%, while the female-only SSM decreased from 13.62 mm at 80% to 6.83 mm at 95%. A complete overview of the mean and standard deviation of the accuracy errors for full-body skeleton SSMs is provided in Appendix B.

#### 3.3.2 Generalization

##### Individual-bone SSMs

Figure 4 depicts the mean generalization errors for models retaining 80%, 90%, and 95% of the variance for the combined male-female, male, and female SSMs. A complete overview of the mean and standard deviation of the generalization error for each structure is provided in Appendix C.

**Figure 4:**
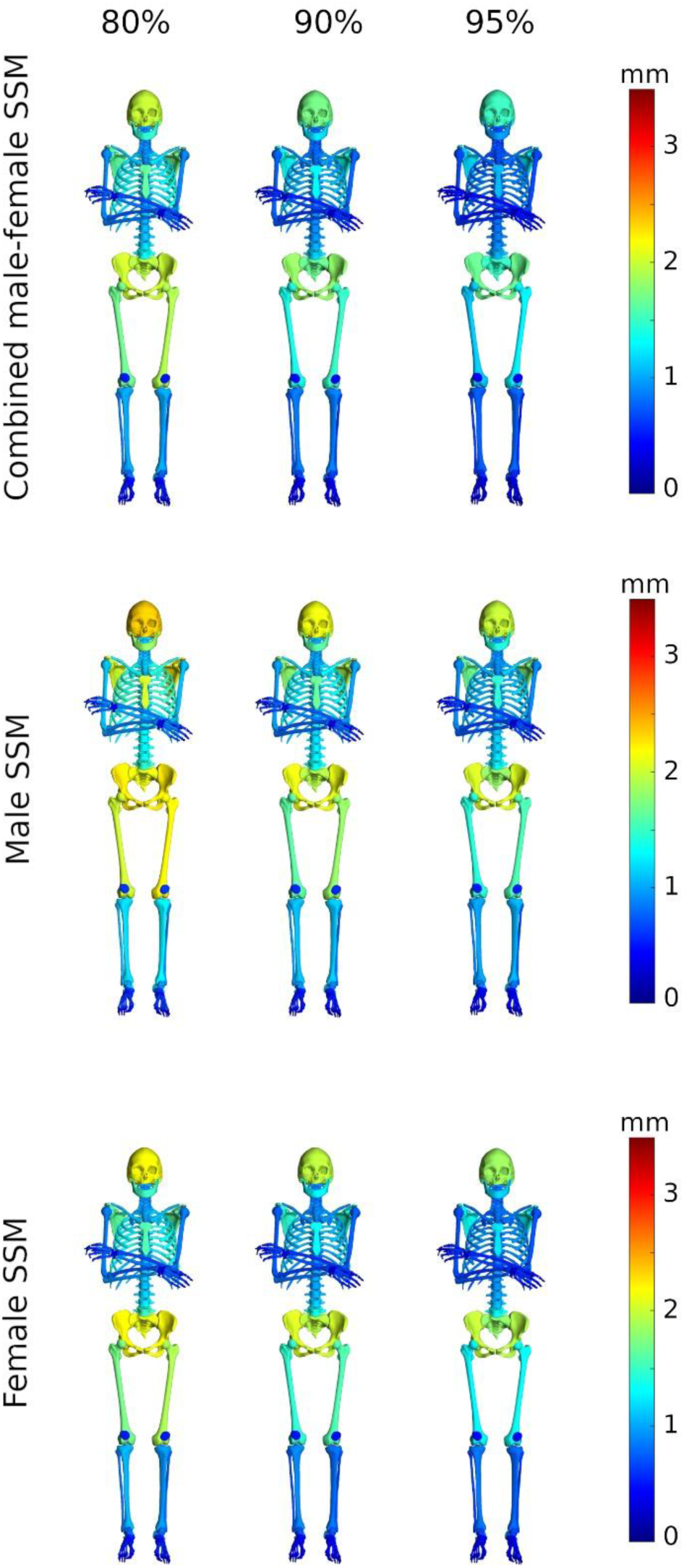
Mean generalization errors for individual bone SSMs retaining 80%, 90% and 95% of the variance for the combined male-female SSM, male SSM and female SSM.

For the combined male-female SSM, mean generalization errors reached maximum values of 2.03, 1.83, and 1.68 mm for 80%, 90%, and 95% of the variance, respectively, with the highest values observed for the pelvis. The lowest mean errors were 0.07, 0.01, and 0.01 mm, respectively, and were observed in the foot and hand.

The sex-specific models yielded maximum mean errors of 2.36, 2.14, and 2.08 mm for the male model and 2.20, 2.06, and 1.99 mm for the female model at 80%, 90%, and 95% variance, respectively. The largest mean errors were observed primarily in the larger skeletal structures, while the lowest values were found in the hand and foot.

##### Full-body skeleton SSM

Mean generalization errors decreased with increasing retained variance, from 17.01 mm at 80% to 13.28 mm at 90% and 10.48 mm at 95% for the combined male-female SSM. For the male-only SSM, errors decreased from 17.93 mm at 80% to 13.12 mm at 95%, while the female-only SSM decreased from 17.83 mm at 80% to 12.53 mm at 95%.

#### 3.3.2 Compactness Individual-bone SSMs

Across the combined male-female, male-only, and female-only SSMs, the numbers of principal components required for 80%, 90%, and 95% variance retention ranged from 1-26, 2-39, and 2-54; 1-18, 2-27, and 2-35; and 1-20, 1-28, and 2-35, respectively (Figure 5). The middle foot phalanges consistently required the fewest components (1-2), whereas the largest numbers were required for the left talus and pelvis in the combined SSM (26, 39, and 54), the right calcaneus and right pelvis in the male SSM (18, 27, and 35), and the right talus in the female SSM (20, 28, and 35).

**Figure 5:**
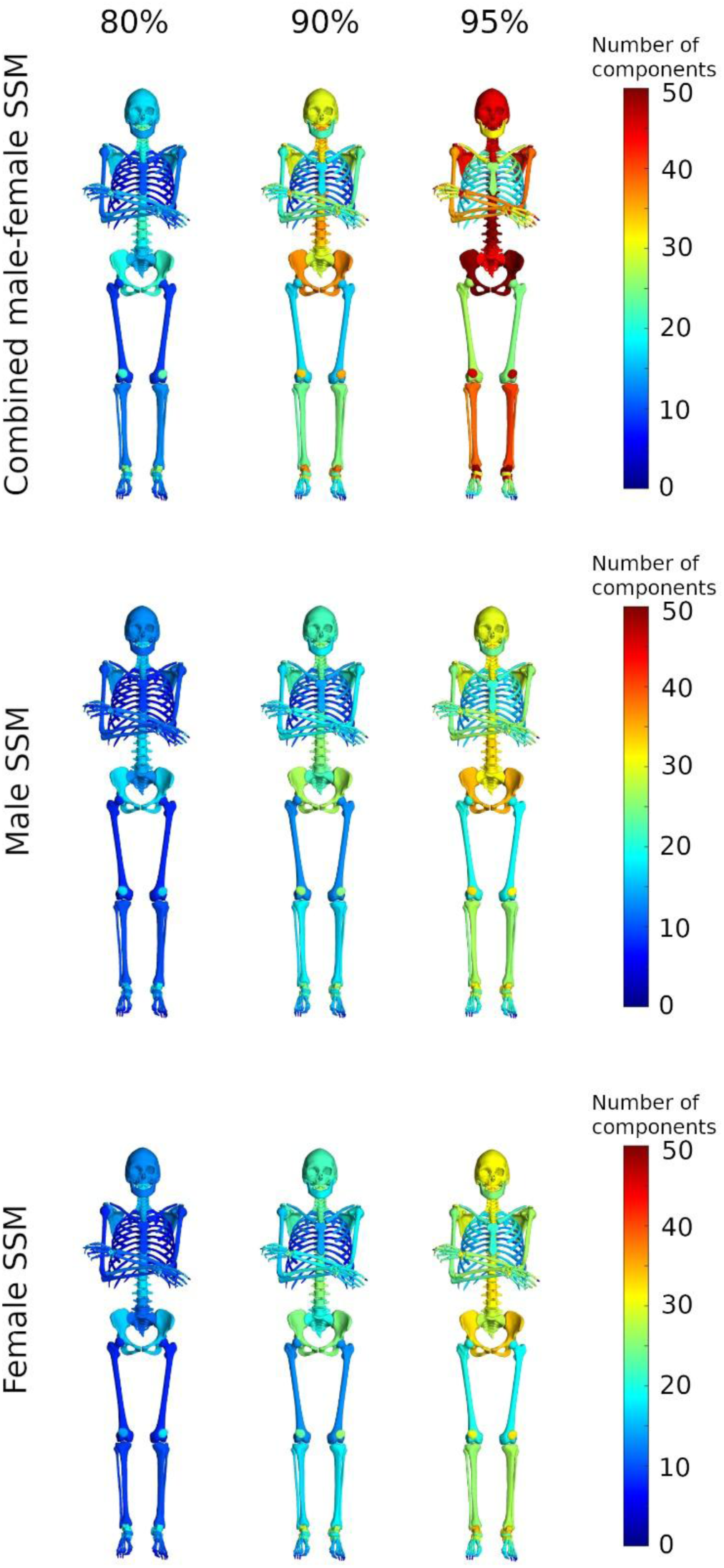
Number of principal component needed to retain 80%, 90% and 95% of the variance for individual bone SSMs for the combined male-female SSM, male SSM and female SSM.

##### Full-body skeleton SSM

The number of principal components required to explain 80%, 90%, and 95% of the variance was 9, 15, and 23 for the combined male-female SSM, 8, 13, and 18 for the male-only SSM, and 8, 13, and 19 for the female-only SSM, respectively.

## 4. Discussion

In this study, we present OpenSkeleton, an open, sex-specific full-body skeletal dataset comprising anatomically corresponding meshes of the complete human skeleton. The dataset addresses an important limitation of existing skeletal shape modelling resources, which have predominantly focused on individual anatomical regions or isolated bones, thereby limiting their application to full-body anatomical modelling. By providing a set of anatomically corresponding full-body skeletons, the proposed dataset enables statistical shape modelling across the entire skeleton.

### 4.1 Dataset evaluation

The individual-bone SSMs showed low reconstruction errors across the skeleton, with both accuracy and generalization improving consistently as more variance was retained. Errors were generally lower for the small bones of the hand and foot and higher for larger structures such as the femur and pelvis, which is consistent with their greater absolute morphological variation and geometric complexity. The compactness of the models varied substantially between structures, indicating that some structures can be represented by a highly compact model, whereas more morphologically variable structures require substantially more components. In the mixed-sex models, the pelvis and individual structures of the ribcage required more components to capture a given proportion of variance than their respective sex-specific models. This is consistent with the well-established sex-related morphological differences in these regions, which contribute to greater variation when male and female shapes are modelled jointly (Audenaert, Pattyn, et al., 2019; Bellemare et al., 2006). Overall, the consistent improvement in accuracy and generalization with increasing retained variance suggests that the additional components capture meaningful inter-subject shape variation, while the variation in compactness highlights differences in morphological complexity between skeletal structures.

The full-body skeletal SSMs showed higher errors than the individual-bone models, primarily reflecting the substantial pose variation present in the dataset. The BOSS model, to the best of the authors knowledge, the only other full-body SSM identified in the literature, used pose-normalized skeletons and reported a generalization error of 3.6 mm for the bones. (Shetty et al., 2023). Differences in sample size, imaging resolution, and pose normalization may contribute to the lower errors reported for BOSS. Pose normalization was not applied in the present study to preserve the original skeletal geometry of the NMDID dataset. The full-body skeleton SSMs were therefore intended primarily to demonstrate the feasibility of full-body skeletal shape modelling using the released dataset. Future work will investigate pose normalization and dataset expansion to improve full-body skeleton SSM performance.

### 4.2 Potential applications

OpenSkeleton enables a broad range of analyses of skeletal morphology. For example, the anatomically corresponding meshes, combined with the available demographic information, can be used to investigate relationships between skeletal shape and subject characteristics such as sex, age, height, and weight through regression or other statistical approaches. Further, the dataset enables the identification and characterization of sex-related morphological differences, for example through clustering or classification methods. Additionally, the full-body representation allows relationships between the shapes of different bones to be investigated, providing opportunities to investigate patterns of morphological covariation across the skeleton. An additional advantage of OpenSkeleton is that anatomically equivalent structures are represented using a shared template topology. For instance, all 24 ribs are modelled with the same mesh topology and establish anatomical correspondence across individuals and across ribs. This consistency enables all ribs to be analyzed within a unified statistical framework, facilitating direct comparisons of shape variation between anatomically equivalent structures. Additionally, anatomical landmarks can be defined once and transferred directly to all equivalent structures. Further, the dataset may also support the development and evaluation of data-driven anatomical scaling methods, providing an alternative to conventional scaling approaches based primarily on body or segment dimensions.

### 4.3 Limitations

There are a couple of limitations that should be considered when using OpenSkeleton. First, the substantial variation in pose between subjects may complicate analyses of the complete skeleton. Although the individual bones are anatomically corresponding, differences in posture and limb positioning introduce geometric variation that is unrelated to intrinsic skeletal morphology. Therefore, full-body statistical analyses may require pose normalization or appropriate rigid transformations to separate morphological variation from positional differences (Agrawal et al., 2020; Fouefack et al., 2020; Khan et al., 2023).

A second limitation concerns the spatial resolution of the imaging data. The 3 mm slice thickness limits the level of anatomical detail that can be reliably captured, particularly for smaller skeletal structures. Therefore, studies focusing on small bones, such as the distal phalanges or carpal bones, may benefit from datasets acquired at higher spatial resolution.

A third limitation concerns the repositioning of UEXT structures into the common coordinate system. As UEXT was acquired separately from LEXT and TORSO, the datasets were aligned using overlapping vertebrae and rigid Procrustes alignment. The very small residual alignment discrepancy (<0.01 mm) demonstrates highly consistent correspondence between the overlapping regions. For structures that were only partially captured in UEXT, the corresponding TORSO structures were therefore used to obtain complete anatomical representations. While this approach enabled integration of the separately acquired regions into a common full-body coordinate system, analyses of spatial relationships between TORSO and UEXT structures should take into account that these regions originated from separate acquisitions.

A final limitation concerns the cadaveric origin and demographic composition of the dataset. The set represents a specific population and, for example, includes only individuals identified as White, which may limit the extent to which the observed morphological variability generalizes to other populations. Future datasets should therefore include more diverse demographic groups, as well as pathological cases, to support broader (clinical) applications.

## 5. Conclusion

In conclusion, we present OpenSkeleton, an open, sex-specific full-body skeletal dataset comprising anatomically corresponding meshes of the complete human skeleton. OpenSkeleton enables statistical shape modelling across the entire skeleton and supports a wide range of data-driven studies of human skeletal morphology, anatomical prediction, and subject-specific modelling.

## CRediT authorship contribution statement

**Kate Duquesne**: Conceptualization, Data curation, Formal analysis, Investigation, Methodology, Validation, Visualization, Writing - original draft, Writing – review and editing. **Veerle Segers**: Writing - review and editing, Funding acquisition. **Thibau Destryker**: Data curation, Writing – review and editing. **Emmanuel Audenaert**: Conceptualization, Supervision, Funding acquisition, Writing – review and editing.

## Funding

This work was supported by one Aspirant Grants from the Research Foundation-Flanders (#1137723N, FWO) and by a Senior Clinical Investigator Fellowship Grant from the Research Foundation-Flanders (#1842619N, FWO).

## Declaration of competing interest

The authors declare no competing interests.

## Acknowledgements

The authors would like to express their sincere gratitude to Braïm Azzi, Leonie Van Vynckt, Victor Pas, Thibau Destryker, Katrien Moelants, Catho Sadones, Lubbe Van Gucht, Adris Molnar, and the BioCAT team including Aline Van Oevelen, Marlies Verleyen, Roel Huysentruyt, Ide Van den Borre, Jing Li, Sara Kowsar, Armin Omidvar, Weilong Xu and Yukun He (Ghent University) for their dedicated support in the data segmentation process.

## Appendix A

This appendix summarizes the mean and standard deviation of the edge length, and number of vertices for each structure for the mean shape in a combined male-female linear statistical shape model.

|  | **Edge length [mm]** | **Number of vertices** |  |
|---|---|---|---|
| **Full body skeleton** | 1.30 ± 0.42 | 720895 |  |
| **Head** | 1.35 ± 0.24 | 96028 |  |
| **Jaw** | 1.16 ± 0.25 | 13846 |  |
| **C1** | 0.98 ± 0.21 | 5373 |  |
| **C2** | 1.02 ± 0.24 | 5448 |  |
| **C3** | 0.99 ± 0.27 | 4655 |  |
| **C4** | 1.00 ± 0.26 | 4655 |  |
| **C5** | 1.02 ± 0.27 | 4655 |  |
| **C6** | 1.08 ± 0.30 | 4655 |  |
| **C7** | 1.17 ± 0.39 | 4655 |  |
| **Clavicula_R** | 1.21 ± 0.17 | 5195 |  |
| **Scapula_R** | 1.25 ± 0.22 | 20238 |  |
| **Humerus_R** | 1.46 ± 0.40 | 13138 |  |
| **Radius_R** | 1.16 ± 0.34 | 8551 |  |
| **Ulna_R** | 1.25 ± 0.34 | 8570 |  |
| **HandLuna_R** | 1.38 ± 0.28 | 350 |  |
| **HandScaphoid_R** | 1.08 ± 0.22 | 710 |  |
| **HandTriquetrum_R** | 1.32 ± 0.27 | 310 |  |
| **HandPisiform_R** | 0.51 ± 0.10 | 1090 |  |
| **HandHamata_R** | 1.21 ± 0.26 | 595 |  |
| **HandCapitatum_R** | 1.15 ± 0.21 | 615 |  |
| **HandTrapezoideum_R** | 0.98 ± 0.18 | 450 |  |
| **HandTrapezium_R** | 1.28 ± 0.23 | 400 |  |
| **HandMeta1_R** | 0.96 ± 0.23 | 1680 |  |
| **HandMeta2_R** | 1.16 ± 0.31 | 1680 |  |
| **HandMeta3_R** | 1.10 ± 0.28 | 1680 |  |
| **HandMeta4_R** | 0.95 ± 0.25 | 1680 |  |
| **HandMeta5_R** | 0.91 ± 0.21 | 1680 |  |
| **HandProxP1_R** | 1.00 ± 0.21 | 885 |  |
| **HandProxP2_R** | 1.19 ± 0.29 | 885 |  |
| **HandProxP3_R** | 1.30 ± 0.34 | 885 |  |
| **HandProxP4_R** | 1.19 ± 0.31 | 885 |  |
| **HandProxP5_R** | 0.95 ± 0.22 | 885 |  |
| **HandMidP2_R** | 0.76 ± 0.15 | 885 |  |
| **HandMidP3_R** | 0.84 ± 0.17 | 885 |  |
| **HandMidP4_R** | 0.76 ± 0.16 | 885 |  |
| **HandMidP5_R** | 0.56 ± 0.11 | 885 |  |
| **HandDistP1_R** | 1.01 ± 0.20 | 420 |  |
| **HandDistP2_R** | 0.76 ± 0.14 | 420 |  |
| **HandDistP3_R** | 0.70 ± 0.15 | 420 |  |
| **HandDistP4_R** | 0.68 ± 0.15 | 420 |  |
| **HandDistP5_R** | 0.59 ± 0.11 | 420 |  |
| **Clavicula_L** | 1.21 ± 0.17 | 5195 |  |
| **Scapula_L** | 1.25 ± 0.22 | 20238 |  |
| **Humerus_L** | 1.45 ± 0.37 | 13138 |  |
| **Radius_L** | 1.15 ± 0.34 | 8551 |  |
| **Ulna_L** | 1.24 ± 0.34 | 8570 |  |
| **HandLuna_L** | 1.38 ± 0.27 | 350 |  |
| **HandScaphoid_L** | 1.08 ± 0.21 | 710 |  |
| **HandTriquetrum_L** | 1.29 ± 0.26 | 310 |  |
| **HandPisiform_L** | 0.57 ± 0.10 | 1090 |  |
| **HandHamata_L** | 1.19 ± 0.25 | 595 |  |
| **HandCapitatum_L** | 1.17 ± 0.22 | 615 |  |
| **HandTrapezoideum_L** | 1.00 ± 0.19 | 450 |  |
| **HandTrapezium_L** | 1.28 ± 0.23 | 400 |  |
| **HandMeta1_L** | 0.97 ± 0.23 | 1680 |  |
| **HandMeta2_L** | 1.17 ± 0.32 | 1680 |  |
| **HandMeta3_L** | 1.12 ± 0.30 | 1680 |  |
| **HandMeta4_L** | 0.96 ± 0.26 | 1680 |  |
| **HandMeta5_L** | 0.92 ± 0.22 | 1680 |  |
| **HandProxP1_L** | 1.01 ± 0.21 | 885 |  |
| **HandProxP2_L** | 1.19 ± 0.30 | 885 |  |
| **HandProxP3_L** | 1.29 ± 0.33 | 885 |  |
| **HandProxP4_L** | 1.17 ± 0.30 | 885 |  |
| **HandProxP5_L** | 0.94 ± 0.22 | 885 |  |
| **HandMidP2_L** | 0.74 ± 0.15 | 885 |  |
| **HandMidP3_L** | 0.80 ± 0.16 | 885 |  |
| **HandMidP4_L** | 0.74 ± 0.15 | 885 |  |
| **HandMidP5_L** | 0.58 ± 0.11 | 885 |  |
| **HandDistP1_L** | 1.01 ± 0.22 | 420 |  |
| **HandDistP2_L** | 0.68 ± 0.12 | 420 |  |
| **HandDistP3_L** | 0.67 ± 0.15 | 420 |  |
| **HandDistP4_L** | 0.66 ± 0.14 | 420 |  |
| **HandDistP5_L** | 0.58 ± 0.11 | 420 |  |
| **Rib1_R** | 1.85 ± 0.79 | 1872 |  |
| **Rib2_R** | 1.88 ± 0.54 | 1872 |  |
| **Rib3_R** | 2.06 ± 0.51 | 1872 |  |
| **Rib4_R** | 2.23 ± 0.51 | 1872 |  |
| **Rib5_R** | 2.32 ± 0.50 | 1872 |  |
| **Rib6_R** | 2.37 ± 0.51 | 1872 |  |
| **Rib7_R** | 2.41 ± 0.54 | 1872 |  |
| **Rib8_R** | 2.32 ± 0.53 | 1872 |  |
| **Rib9_R** | 2.20 ± 0.51 | 1872 |  |
| **Rib10_R** | 2.03 ± 0.51 | 1872 |  |
| **Rib11_R** | 1.76 ± 0.52 | 1872 |  |
| **Rib12_R** | 1.29 ± 0.53 | 1872 |  |
| **Rib1_L** | 1.87 ± 0.79 | 1872 |  |
| **Rib2_L** | 1.89 ± 0.53 | 1872 |  |
| **Rib3_L** | 2.06 ± 0.52 | 1872 |  |
| **Rib4_L** | 2.22 ± 0.51 | 1872 |  |
| **Rib5_L** | 2.32 ± 0.51 | 1872 |  |
| **Rib6_L** | 2.39 ± 0.52 | 1872 |  |
| **Rib7_L** | 2.40 ± 0.54 | 1872 |  |
| **Rib8_L** | 2.33 ± 0.55 | 1872 |  |
| **Rib9_L** | 2.21 ± 0.54 | 1872 |  |
| **Rib10_L** | 2.04 ± 0.51 | 1872 |  |
| **Rib11_L** | 1.76 ± 0.52 | 1872 |  |
| **Rib12_L** | 1.28 ± 0.52 | 1872 |  |
| **Sternum** | 1.21 ± 0.29 | 9352 |  |
| **T1** | 1.13 ± 0.36 | 5332 |  |
| **T2** | 1.12 ± 0.29 | 5332 |  |
| **T3** | 1.10 ± 0.26 | 5332 |  |
| **T4** | 1.11 ± 0.24 | 5332 |  |
| **T5** | 1.14 ± 0.25 | 5332 |  |
| **T6** | 1.17 ± 0.25 | 5332 |  |
| **T7** | 1.20 ± 0.25 | 5332 |  |
| **T8** | 1.21 ± 0.26 | 5332 |  |
| **T9** | 1.24 ± 0.26 | 5332 |  |
| **T10** | 1.26 ± 0.28 | 5332 |  |
| **T11** | 1.30 ± 0.34 | 5332 |  |
| **T12** | 1.39 ± 0.41 | 5332 |  |
| **L1** | 1.38 ± 0.36 | 6282 |  |
| **L2** | 1.45 ± 0.37 | 6282 |  |
| **L3** | 1.48 ± 0.38 | 6282 |  |
| **L4** | 1.45 ± 0.31 | 6282 |  |
| **L5** | 1.44 ± 0.26 | 6282 |  |
| **Sacrum** | 1.35 ± 0.24 | 20999 |  |
| **Pelvis_R** | 1.43 ± 0.30 | 25968 |  |
| **Femur_R** | 1.62 ± 0.29 | 21097 |  |
| **Patella_R** | 0.92 ± 0.18 | 3825 |  |
| **Tibia_R** | 1.30 ± 0.25 | 21991 |  |
| **Fibula_R** | 0.93 ± 0.20 | 17206 |  |
| **Tal_R** | 1.14 ± 0.25 | 4048 |  |
| **Cal_R** | 1.22 ± 0.23 | 5774 |  |
| **Nav_R** | 1.32 ± 0.27 | 1320 |  |
| **MedCun_R** | 1.38 ± 0.26 | 1060 |  |
| **InterCun_R** | 0.97 ± 0.26 | 1095 |  |
| **LatCun_R** | 1.31 ± 0.24 | 790 |  |
| **Cub_R** | 1.35 ± 0.24 | 1310 |  |
| **FootMeta1_R** | 1.44 ± 0.36 | 1680 |  |
| **FootMeta2_R** | 1.30 ± 0.48 | 1680 |  |
| **FootMeta3_R** | 1.23 ± 0.48 | 1680 |  |
| **FootMeta4_R** | 1.21 ± 0.52 | 1680 |  |
| **FootMeta5_R** | 1.20 ± 0.53 | 1680 |  |
| **FootProxP1_R** | 1.25 ± 0.25 | 885 |  |
| **FootProxP2_R** | 0.90 ± 0.21 | 885 |  |
| **FootProxP3_R** | 0.81 ± 0.20 | 885 |  |
| **FootProxP4_R** | 0.77 ± 0.19 | 885 |  |
| **FootProxP5_R** | 0.75 ± 0.16 | 885 |  |
| **FootMidP2_R** | 0.55 ± 0.12 | 885 |  |
| **FootMidP3_R** | 0.50 ± 0.13 | 885 |  |
| **FootMidP4_R** | 0.46 ± 0.13 | 885 |  |
| **FootMidP5_R** | 0.42 ± 0.13 | 885 |  |
| **FootDistP1_R** | 1.31 ± 0.33 | 420 |  |
| **FootDistP2_R** | 0.66 ± 0.13 | 420 |  |
| **FootDistP3_R** | 0.64 ± 0.12 | 420 |  |
| **FootDistP4_R** | 0.60 ± 0.11 | 420 |  |
| **FootDistP5_R** | 0.52 ± 0.10 | 420 |  |
| **FootSesaMed_R** | 0.94 ± 0.16 | 250 |  |
| **FootSesaLat_R** | 0.98 ± 0.16 | 250 |  |
| **Pelvis_L** | 1.43 ± 0.30 | 25968 |  |
| **Femur_L** | 1.64 ± 0.30 | 21097 |  |
| **Patella_L** | 0.95 ± 0.19 | 3825 |  |
| **Tibia_L** | 1.31 ± 0.26 | 21991 |  |
| **Fibula_L** | 0.94 ± 0.20 | 17206 |  |
| **Tal_L** | 1.16 ± 0.25 | 4048 |  |
| **Cal_L** | 1.24 ± 0.23 | 5774 |  |
| **Nav_L** | 1.33 ± 0.27 | 1320 |  |
| **MedCun_L** | 1.40 ± 0.26 | 1060 |  |
| **InterCun_L** | 1.00 ± 0.27 | 1095 |  |
| **LatCun_L** | 1.30 ± 0.23 | 790 |  |
| **Cub_L** | 1.35 ± 0.24 | 1310 |  |
| **FootMeta1_L** | 1.46 ± 0.37 | 1680 |  |
| **FootMeta2_L** | 1.30 ± 0.47 | 1680 |  |
| **FootMeta3_L** | 1.23 ± 0.48 | 1680 |  |
| **FootMeta4_L** | 1.20 ± 0.51 | 1680 |  |
| **FootMeta5_L** | 1.19 ± 0.52 | 1680 |  |
| **FootProxP1_L** | 1.26 ± 0.26 | 885 |  |
| **FootProxP2_L** | 0.88 ± 0.20 | 885 |  |
| **FootProxP3_L** | 0.80 ± 0.19 | 885 |  |
| **FootProxP4_L** | 0.77 ± 0.18 | 885 |  |
| **FootProxP5_L** | 0.73 ± 0.16 | 885 |  |
| **FootMidP2_L** | 0.57 ± 0.13 | 885 |  |
| **FootMidP3_L** | 0.51 ± 0.13 | 885 |  |
| **FootMidP4_L** | 0.46 ± 0.12 | 885 |  |
| **FootMidP5_L** | 0.44 ± 0.13 | 885 |  |
| **FootDistP1_L** | 1.32 ± 0.30 | 420 |  |
| **FootDistP2_L** | 0.68 ± 0.13 | 420 |  |
| **FootDistP3_L** | 0.65 ± 0.13 | 420 |  |
| **FootDistP4_L** | 0.62 ± 0.12 | 420 |  |
| **FootDistP5_L** | 0.56 ± 0.11 | 420 |  |
| **FootSesaMed_L** | 0.95 ± 0.16 | 250 |  |
| **FootSesaLat_L** | 0.95 ± 0.15 | 250 |  |
| **Tal_R** | 0.44 ± 0.07 | 0.31 ± 0.05 | 0.21 ± 0.05 |
| **Cal_R** | 0.61 ± 0.08 | 0.43 ± 0.06 | 0.30 ± 0.06 |
| **Nav_R** | 0.35 ± 0.06 | 0.25 ± 0.04 | 0.17 ± 0.03 |
| **MedCun_R** | 0.29 ± 0.04 | 0.21 ± 0.04 | 0.15 ± 0.04 |
| **InterCun_R** | 0.34 ± 0.05 | 0.24 ± 0.03 | 0.17 ± 0.03 |
| **LatCun_R** | 0.25 ± 0.03 | 0.18 ± 0.03 | 0.13 ± 0.02 |
| **Cub_R** | 0.33 ± 0.05 | 0.23 ± 0.04 | 0.16 ± 0.03 |
| **FootMeta1_R** | 0.37 ± 0.06 | 0.26 ± 0.04 | 0.18 ± 0.03 |
| **FootMeta2_R** | 0.40 ± 0.06 | 0.29 ± 0.04 | 0.20 ± 0.03 |
| **FootMeta3_R** | 0.37 ± 0.06 | 0.25 ± 0.04 | 0.18 ± 0.03 |
| **FootMeta4_R** | 0.36 ± 0.04 | 0.25 ± 0.04 | 0.17 ± 0.03 |
| **FootMeta5_R** | 0.40 ± 0.07 | 0.28 ± 0.05 | 0.19 ± 0.03 |
| **FootProxP1_R** | 0.34 ± 0.10 | 0.24 ± 0.06 | 0.16 ± 0.04 |
| **FootProxP2_R** | 0.26 ± 0.08 | 0.18 ± 0.05 | 0.13 ± 0.03 |
| **FootProxP3_R** | 0.26 ± 0.07 | 0.19 ± 0.05 | 0.13 ± 0.04 |
| **FootProxP4_R** | 0.26 ± 0.07 | 0.18 ± 0.05 | 0.12 ± 0.03 |
| **FootProxP5_R** | 0.21 ± 0.06 | 0.15 ± 0.05 | 0.11 ± 0.02 |
| **FootMidP2_R** | 0.19 ± 0.12 | 0.09 ± 0.07 | 0.09 ± 0.07 |
| **FootMidP3_R** | 0.21 ± 0.14 | 0.09 ± 0.07 | 0.09 ± 0.07 |
| **FootMidP4_R** | 0.08 ± 0.06 | 0.08 ± 0.06 | 0.05 ± 0.04 |
| **FootMidP5_R** | 0.07 ± 0.05 | 0.07 ± 0.05 | 0.02 ± 0.01 |
| **FootDistP1_R** | 0.26 ± 0.09 | 0.19 ± 0.05 | 0.13 ± 0.03 |
| **FootDistP2_R** | 0.10 ± 0.09 | 0.06 ± 0.06 | 0.05 ± 0.04 |
| **FootDistP3_R** | 0.12 ± 0.10 | 0.10 ± 0.07 | 0.05 ± 0.04 |
| **FootDistP4_R** | 0.10 ± 0.06 | 0.10 ± 0.06 | 0.06 ± 0.04 |
| **FootDistP5_R** | 0.14 ± 0.11 | 0.10 ± 0.06 | 0.06 ± 0.04 |
| **FootSesaMed_R** | 0.12 ± 0.05 | 0.09 ± 0.04 | 0.06 ± 0.03 |
| **FootSesaLat_R** | 0.12 ± 0.05 | 0.08 ± 0.04 | 0.06 ± 0.03 |
| **Pelvis_L** | 1.46 ± 0.21 | 1.01 ± 0.17 | 0.70 ± 0.19 |
| **Femur_L** | 1.40 ± 0.24 | 1.01 ± 0.18 | 0.73 ± 0.12 |
| **Patella_L** | 0.31 ± 0.04 | 0.21 ± 0.04 | 0.14 ± 0.03 |
| **Tibia_L** | 0.68 ± 0.09 | 0.48 ± 0.06 | 0.33 ± 0.09 |
| **Fibula_L** | 0.57 ± 0.07 | 0.41 ± 0.05 | 0.29 ± 0.06 |
| **Tal_L** | 0.46 ± 0.06 | 0.32 ± 0.05 | 0.22 ± 0.05 |
| **Cal_L** | 0.62 ± 0.08 | 0.43 ± 0.07 | 0.30 ± 0.07 |
| **Nav_L** | 0.35 ± 0.05 | 0.25 ± 0.04 | 0.17 ± 0.03 |
| **MedCun_L** | 0.32 ± 0.03 | 0.21 ± 0.03 | 0.15 ± 0.03 |
| **InterCun_L** | 0.32 ± 0.05 | 0.22 ± 0.04 | 0.16 ± 0.03 |
| **LatCun_L** | 0.27 ± 0.03 | 0.19 ± 0.03 | 0.13 ± 0.03 |
| **Cub_L** | 0.37 ± 0.05 | 0.26 ± 0.04 | 0.18 ± 0.04 |
| **FootMeta1_L** | 0.41 ± 0.07 | 0.28 ± 0.05 | 0.20 ± 0.04 |
| **FootMeta2_L** | 0.40 ± 0.05 | 0.29 ± 0.05 | 0.20 ± 0.04 |
| **FootMeta3_L** | 0.36 ± 0.06 | 0.25 ± 0.04 | 0.17 ± 0.03 |

## Appendix B Accuracy

### B.1 Combined male-female SSMs

A complete overview of the mean and standard deviation of the accuracy error for each structure for the individual-bone SSMs and full-body skeleton SSM retaining 80%, 90%, and 95% of the variance in the combined male-female SSM.

|  | **80% variance [mm]** | **90% variance [mm]** | **95% variance [mm]** |
|---|---|---|---|
| **Full body skeleton** | 13.86 ± 3.83 | 9.81 ± 3.83 | 6.97 ± 1.47 |
| **Head** | 1.51 ± 0.19 | 1.09 ± 0.12 | 0.76 ± 0.12 |
| **Jaw** | 1.15 ± 0.21 | 0.80 ± 0.11 | 0.56 ± 0.08 |
| **C1** | 0.70 ± 0.08 | 0.50 ± 0.06 | 0.35 ± 0.04 |
| **C2** | 0.62 ± 0.07 | 0.45 ± 0.05 | 0.32 ± 0.04 |
| **C3** | 0.59 ± 0.06 | 0.41 ± 0.05 | 0.29 ± 0.03 |
| **C4** | 0.57 ± 0.06 | 0.40 ± 0.04 | 0.29 ± 0.03 |
| **C5** | 0.61 ± 0.07 | 0.43 ± 0.05 | 0.31 ± 0.04 |
| **C6** | 0.70 ± 0.07 | 0.50 ± 0.05 | 0.35 ± 0.04 |
| **C7** | 0.66 ± 0.07 | 0.47 ± 0.05 | 0.33 ± 0.04 |
| **Clavicula_R** | 0.93 ± 0.16 | 0.65 ± 0.08 | 0.47 ± 0.07 |
| **Scapula_R** | 1.20 ± 0.15 | 0.83 ± 0.09 | 0.60 ± 0.08 |
| **Humerus_R** | 0.72 ± 0.14 | 0.52 ± 0.07 | 0.37 ± 0.05 |
| **Radius_R** | 0.52 ± 0.09 | 0.37 ± 0.06 | 0.26 ± 0.05 |
| **Ulna_R** | 0.62 ± 0.11 | 0.45 ± 0.07 | 0.32 ± 0.05 |
| **HandLuna_R** | 0.29 ± 0.07 | 0.22 ± 0.06 | 0.15 ± 0.04 |
| **HandScaphoid_R** | 0.31 ± 0.07 | 0.21 ± 0.06 | 0.15 ± 0.04 |
| **HandTriquetrum_R** | 0.23 ± 0.06 | 0.16 ± 0.04 | 0.12 ± 0.03 |
| **HandPisiform_R** | 0.22 ± 0.03 | 0.16 ± 0.02 | 0.11 ± 0.01 |
| **HandHamata_R** | 0.26 ± 0.06 | 0.18 ± 0.05 | 0.13 ± 0.03 |
| **HandCapitatum_R** | 0.29 ± 0.06 | 0.20 ± 0.04 | 0.14 ± 0.03 |
| **HandTrapezoideum_R** | 0.26 ± 0.04 | 0.18 ± 0.02 | 0.13 ± 0.02 |
| **HandTrapezium_R** | 0.25 ± 0.06 | 0.17 ± 0.04 | 0.13 ± 0.03 |
| **HandMeta1_R** | 0.40 ± 0.05 | 0.29 ± 0.03 | 0.20 ± 0.02 |
| **HandMeta2_R** | 0.53 ± 0.09 | 0.38 ± 0.05 | 0.26 ± 0.04 |
| **HandMeta3_R** | 0.60 ± 0.11 | 0.42 ± 0.07 | 0.31 ± 0.04 |
| **HandMeta4_R** | 0.56 ± 0.10 | 0.40 ± 0.06 | 0.28 ± 0.04 |
| **HandMeta5_R** | 0.57 ± 0.11 | 0.40 ± 0.06 | 0.28 ± 0.04 |
| **HandProxP1_R** | 0.30 ± 0.04 | 0.21 ± 0.03 | 0.15 ± 0.02 |
| **HandProxP2_R** | 0.39 ± 0.06 | 0.27 ± 0.04 | 0.20 ± 0.02 |
| **HandProxP3_R** | 0.44 ± 0.08 | 0.31 ± 0.04 | 0.22 ± 0.03 |
| **HandProxP4_R** | 0.46 ± 0.09 | 0.32 ± 0.05 | 0.23 ± 0.03 |
| **HandProxP5_R** | 0.44 ± 0.07 | 0.32 ± 0.05 | 0.22 ± 0.03 |
| **HandMidP2_R** | 0.21 ± 0.06 | 0.15 ± 0.04 | 0.10 ± 0.03 |
| **HandMidP3_R** | 0.25 ± 0.07 | 0.17 ± 0.05 | 0.12 ± 0.03 |
| **HandMidP4_R** | 0.25 ± 0.07 | 0.18 ± 0.05 | 0.13 ± 0.03 |
| **HandMidP5_R** | 0.23 ± 0.06 | 0.16 ± 0.04 | 0.11 ± 0.03 |
| **HandDistP1_R** | 0.23 ± 0.05 | 0.16 ± 0.04 | 0.12 ± 0.04 |
| **HandDistP2_R** | 0.10 ± 0.09 | 0.02 ± 0.02 | 0.02 ± 0.02 |
| **HandDistP3_R** | 0.25 ± 0.08 | 0.17 ± 0.05 | 0.12 ± 0.04 |
| **HandDistP4_R** | 0.26 ± 0.08 | 0.19 ± 0.05 | 0.13 ± 0.04 |
| **HandDistP5_R** | 0.16 ± 0.12 | 0.06 ± 0.06 | 0.06 ± 0.06 |
| **Clavicula_L** | 0.95 ± 0.19 | 0.69 ± 0.10 | 0.49 ± 0.07 |
| **Scapula_L** | 1.25 ± 0.19 | 0.87 ± 0.09 | 0.62 ± 0.09 |
| **Humerus_L** | 0.69 ± 0.13 | 0.51 ± 0.06 | 0.35 ± 0.06 |
| **Radius_L** | 0.49 ± 0.08 | 0.35 ± 0.05 | 0.25 ± 0.04 |
| **Ulna_L** | 0.60 ± 0.10 | 0.43 ± 0.06 | 0.30 ± 0.05 |
| **HandLuna_L** | 0.31 ± 0.07 | 0.22 ± 0.06 | 0.16 ± 0.04 |
| **HandScaphoid_L** | 0.29 ± 0.08 | 0.21 ± 0.06 | 0.15 ± 0.04 |
| **HandTriquetrum_L** | 0.23 ± 0.07 | 0.17 ± 0.05 | 0.12 ± 0.03 |
| **HandPisiform_L** | 0.23 ± 0.03 | 0.17 ± 0.02 | 0.12 ± 0.02 |
| **HandHamata_L** | 0.26 ± 0.06 | 0.18 ± 0.05 | 0.13 ± 0.03 |
| **HandCapitatum_L** | 0.25 ± 0.05 | 0.18 ± 0.04 | 0.13 ± 0.03 |
| **HandTrapezoideum_L** | 0.24 ± 0.04 | 0.18 ± 0.02 | 0.12 ± 0.02 |
| **HandTrapezium_L** | 0.22 ± 0.06 | 0.15 ± 0.04 | 0.11 ± 0.03 |
| **HandMeta1_L** | 0.40 ± 0.05 | 0.29 ± 0.03 | 0.20 ± 0.02 |
| **HandMeta2_L** | 0.51 ± 0.08 | 0.36 ± 0.05 | 0.25 ± 0.03 |
| **HandMeta3_L** | 0.62 ± 0.12 | 0.43 ± 0.07 | 0.32 ± 0.04 |
| **HandMeta4_L** | 0.52 ± 0.09 | 0.38 ± 0.06 | 0.27 ± 0.04 |
| **HandMeta5_L** | 0.51 ± 0.09 | 0.37 ± 0.05 | 0.26 ± 0.04 |
| **HandProxP1_L** | 0.31 ± 0.04 | 0.22 ± 0.03 | 0.15 ± 0.02 |
| **HandProxP2_L** | 0.41 ± 0.06 | 0.29 ± 0.04 | 0.20 ± 0.03 |
| **HandProxP3_L** | 0.44 ± 0.07 | 0.31 ± 0.04 | 0.22 ± 0.03 |
| **HandProxP4_L** | 0.49 ± 0.08 | 0.34 ± 0.05 | 0.24 ± 0.03 |
| **HandProxP5_L** | 0.43 ± 0.07 | 0.31 ± 0.04 | 0.22 ± 0.03 |
| **HandMidP2_L** | 0.23 ± 0.06 | 0.17 ± 0.04 | 0.12 ± 0.03 |
| **HandMidP3_L** | 0.26 ± 0.07 | 0.18 ± 0.05 | 0.13 ± 0.04 |
| **HandMidP4_L** | 0.26 ± 0.07 | 0.18 ± 0.05 | 0.13 ± 0.04 |
| **HandMidP5_L** | 0.21 ± 0.06 | 0.15 ± 0.04 | 0.10 ± 0.03 |
| **HandDistP1_L** | 0.28 ± 0.07 | 0.20 ± 0.06 | 0.14 ± 0.04 |
| **HandDistP2_L** | 0.12 ± 0.11 | 0.05 ± 0.05 | 0.05 ± 0.05 |
| **HandDistP3_L** | 0.23 ± 0.06 | 0.17 ± 0.04 | 0.11 ± 0.03 |
| **HandDistP4_L** | 0.26 ± 0.09 | 0.18 ± 0.07 | 0.13 ± 0.05 |
| **HandDistP5_L** | 0.12 ± 0.08 | 0.03 ± 0.02 | 0.03 ± 0.02 |
| **Rib1_R** | 1.02 ± 0.24 | 0.71 ± 0.15 | 0.51 ± 0.10 |
| **Rib2_R** | 1.17 ± 0.22 | 0.85 ± 0.14 | 0.59 ± 0.10 |
| **Rib3_R** | 1.17 ± 0.25 | 0.86 ± 0.15 | 0.62 ± 0.10 |
| **Rib4_R** | 1.21 ± 0.30 | 0.88 ± 0.17 | 0.65 ± 0.11 |
| **Rib5_R** | 1.20 ± 0.26 | 0.92 ± 0.18 | 0.65 ± 0.10 |
| **Rib6_R** | 1.33 ± 0.39 | 0.98 ± 0.23 | 0.69 ± 0.15 |
| **Rib7_R** | 1.30 ± 0.38 | 0.98 ± 0.21 | 0.70 ± 0.14 |
| **Rib8_R** | 1.28 ± 0.34 | 0.91 ± 0.20 | 0.66 ± 0.13 |
| **Rib9_R** | 1.08 ± 0.28 | 0.80 ± 0.14 | 0.57 ± 0.09 |
| **Rib10_R** | 1.00 ± 0.28 | 0.71 ± 0.16 | 0.51 ± 0.09 |
| **Rib11_R** | 0.84 ± 0.20 | 0.60 ± 0.11 | 0.43 ± 0.07 |
| **Rib12_R** | 1.01 ± 0.33 | 0.70 ± 0.17 | 0.51 ± 0.10 |
| **Rib1_L** | 1.04 ± 0.25 | 0.77 ± 0.16 | 0.54 ± 0.11 |
| **Rib2_L** | 1.15 ± 0.22 | 0.83 ± 0.13 | 0.58 ± 0.09 |
| **Rib3_L** | 1.19 ± 0.24 | 0.87 ± 0.14 | 0.61 ± 0.09 |
| **Rib4_L** | 1.25 ± 0.31 | 0.91 ± 0.18 | 0.65 ± 0.11 |
| **Rib5_L** | 1.23 ± 0.31 | 0.93 ± 0.21 | 0.68 ± 0.10 |
| **Rib6_L** | 1.29 ± 0.33 | 0.94 ± 0.23 | 0.68 ± 0.13 |
| **Rib7_L** | 1.33 ± 0.36 | 1.03 ± 0.23 | 0.72 ± 0.12 |
| **Rib8_L** | 1.22 ± 0.28 | 0.91 ± 0.18 | 0.65 ± 0.11 |
| **Rib9_L** | 1.07 ± 0.21 | 0.80 ± 0.14 | 0.57 ± 0.09 |
| **Rib10_L** | 0.96 ± 0.22 | 0.72 ± 0.16 | 0.50 ± 0.09 |
| **Rib11_L** | 0.84 ± 0.20 | 0.61 ± 0.11 | 0.43 ± 0.06 |
| **Rib12_L** | 0.69 ± 0.27 | 0.49 ± 0.13 | 0.36 ± 0.07 |
| **Sternum** | 1.34 ± 0.29 | 0.97 ± 0.16 | 0.68 ± 0.10 |
| **T1** | 0.67 ± 0.08 | 0.48 ± 0.05 | 0.34 ± 0.04 |
| **T2** | 0.67 ± 0.07 | 0.48 ± 0.05 | 0.33 ± 0.04 |
| **T3** | 0.65 ± 0.07 | 0.45 ± 0.04 | 0.33 ± 0.04 |
| **T4** | 0.67 ± 0.08 | 0.47 ± 0.05 | 0.34 ± 0.04 |
| **T5** | 0.64 ± 0.06 | 0.46 ± 0.05 | 0.33 ± 0.03 |
| **T6** | 0.63 ± 0.07 | 0.46 ± 0.04 | 0.32 ± 0.04 |
| **T7** | 0.62 ± 0.07 | 0.44 ± 0.04 | 0.31 ± 0.04 |
| **T8** | 0.62 ± 0.06 | 0.43 ± 0.03 | 0.31 ± 0.04 |
| **T9** | 0.62 ± 0.06 | 0.43 ± 0.04 | 0.30 ± 0.03 |
| **T10** | 0.66 ± 0.06 | 0.46 ± 0.05 | 0.32 ± 0.04 |
| **T11** | 0.72 ± 0.07 | 0.52 ± 0.05 | 0.37 ± 0.04 |
| **T12** | 0.79 ± 0.10 | 0.57 ± 0.06 | 0.40 ± 0.05 |
| **L1** | 0.75 ± 0.08 | 0.53 ± 0.06 | 0.37 ± 0.05 |
| **L2** | 0.73 ± 0.07 | 0.51 ± 0.05 | 0.36 ± 0.05 |
| **L3** | 0.78 ± 0.08 | 0.55 ± 0.05 | 0.39 ± 0.05 |
| **L4** | 0.82 ± 0.08 | 0.58 ± 0.06 | 0.41 ± 0.05 |
| **L5** | 1.00 ± 0.13 | 0.71 ± 0.08 | 0.50 ± 0.08 |
| **Sacrum** | 1.48 ± 0.18 | 1.06 ± 0.11 | 0.74 ± 0.09 |
| **Pelvis_R** | 1.53 ± 0.17 | 1.09 ± 0.12 | 0.76 ± 0.12 |
| **Femur_R** | 1.37 ± 0.24 | 1.01 ± 0.14 | 0.70 ± 0.09 |
| **Patella_R** | 0.33 ± 0.03 | 0.23 ± 0.03 | 0.16 ± 0.02 |
| **Tibia_R** | 0.78 ± 0.14 | 0.55 ± 0.07 | 0.39 ± 0.06 |
| **Fibula_R** | 0.64 ± 0.11 | 0.46 ± 0.06 | 0.33 ± 0.05 |
| **Tal_R** | 0.50 ± 0.06 | 0.35 ± 0.05 | 0.25 ± 0.04 |
| **Cal_R** | 0.65 ± 0.07 | 0.46 ± 0.05 | 0.32 ± 0.04 |
| **Nav_R** | 0.35 ± 0.06 | 0.26 ± 0.04 | 0.19 ± 0.03 |
| **MedCun_R** | 0.30 ± 0.03 | 0.22 ± 0.03 | 0.15 ± 0.02 |
| **InterCun_R** | 0.33 ± 0.04 | 0.23 ± 0.03 | 0.16 ± 0.02 |
| **LatCun_R** | 0.26 ± 0.03 | 0.18 ± 0.02 | 0.13 ± 0.02 |
| **Cub_R** | 0.35 ± 0.06 | 0.25 ± 0.04 | 0.18 ± 0.03 |
| **FootMeta1_R** | 0.38 ± 0.07 | 0.27 ± 0.06 | 0.19 ± 0.04 |
| **FootMeta2_R** | 0.41 ± 0.08 | 0.30 ± 0.05 | 0.22 ± 0.03 |
| **FootMeta3_R** | 0.38 ± 0.06 | 0.26 ± 0.04 | 0.19 ± 0.03 |
| **FootMeta4_R** | 0.40 ± 0.08 | 0.28 ± 0.05 | 0.19 ± 0.03 |
| **FootMeta5_R** | 0.39 ± 0.08 | 0.28 ± 0.04 | 0.21 ± 0.03 |
| **FootProxP1_R** | 0.33 ± 0.09 | 0.25 ± 0.07 | 0.17 ± 0.05 |
| **FootProxP2_R** | 0.26 ± 0.08 | 0.18 ± 0.06 | 0.13 ± 0.04 |
| **FootProxP3_R** | 0.28 ± 0.08 | 0.19 ± 0.06 | 0.13 ± 0.04 |
| **FootProxP4_R** | 0.25 ± 0.07 | 0.18 ± 0.05 | 0.13 ± 0.04 |
| **FootProxP5_R** | 0.23 ± 0.07 | 0.16 ± 0.05 | 0.11 ± 0.04 |
| **FootMidP2_R** | 0.19 ± 0.12 | 0.09 ± 0.07 | 0.09 ± 0.07 |
| **FootMidP3_R** | 0.22 ± 0.13 | 0.10 ± 0.09 | 0.05 ± 0.05 |
| **FootMidP4_R** | 0.08 ± 0.07 | 0.08 ± 0.07 | 0.05 ± 0.04 |
| **FootMidP5_R** | 0.07 ± 0.05 | 0.07 ± 0.05 | 0.03 ± 0.02 |
| **FootDistP1_R** | 0.27 ± 0.09 | 0.19 ± 0.07 | 0.13 ± 0.04 |
| **FootDistP2_R** | 0.10 ± 0.09 | 0.08 ± 0.08 | 0.05 ± 0.06 |
| **FootDistP3_R** | 0.13 ± 0.10 | 0.10 ± 0.09 | 0.06 ± 0.06 |
| **FootDistP4_R** | 0.12 ± 0.08 | 0.09 ± 0.07 | 0.05 ± 0.04 |
| **FootDistP5_R** | 0.14 ± 0.11 | 0.09 ± 0.07 | 0.07 ± 0.05 |
| **FootSesaMed_R** | 0.13 ± 0.07 | 0.09 ± 0.05 | 0.06 ± 0.04 |
| **FootSesaLat_R** | 0.12 ± 0.07 | 0.08 ± 0.05 | 0.06 ± 0.04 |
| **Pelvis_L** | 1.51 ± 0.18 | 1.07 ± 0.13 | 0.75 ± 0.14 |
| **Femur_L** | 1.49 ± 0.30 | 1.06 ± 0.16 | 0.77 ± 0.11 |
| **Patella_L** | 0.32 ± 0.03 | 0.23 ± 0.02 | 0.16 ± 0.02 |
| **Tibia_L** | 0.75 ± 0.14 | 0.53 ± 0.07 | 0.38 ± 0.07 |
| **Fibula_L** | 0.58 ± 0.09 | 0.41 ± 0.04 | 0.29 ± 0.03 |
| **Tal_L** | 0.48 ± 0.05 | 0.34 ± 0.04 | 0.24 ± 0.03 |
| **Cal_L** | 0.67 ± 0.06 | 0.49 ± 0.05 | 0.34 ± 0.04 |
| **Nav_L** | 0.36 ± 0.06 | 0.26 ± 0.04 | 0.18 ± 0.03 |
| **MedCun_L** | 0.31 ± 0.04 | 0.22 ± 0.03 | 0.15 ± 0.02 |
| **InterCun_L** | 0.32 ± 0.04 | 0.22 ± 0.03 | 0.15 ± 0.02 |
| **LatCun_L** | 0.26 ± 0.03 | 0.19 ± 0.02 | 0.13 ± 0.02 |
| **Cub_L** | 0.37 ± 0.07 | 0.27 ± 0.04 | 0.19 ± 0.03 |
| **FootMeta1_L** | 0.41 ± 0.08 | 0.30 ± 0.06 | 0.21 ± 0.04 |
| **FootMeta2_L** | 0.42 ± 0.08 | 0.30 ± 0.05 | 0.21 ± 0.03 |
| **FootMeta3_L** | 0.37 ± 0.08 | 0.26 ± 0.04 | 0.18 ± 0.03 |
| **FootMeta4_L** | 0.39 ± 0.07 | 0.28 ± 0.04 | 0.19 ± 0.03 |
| **FootMeta5_L** | 0.39 ± 0.08 | 0.28 ± 0.05 | 0.20 ± 0.03 |
| **FootProxP1_L** | 0.36 ± 0.11 | 0.25 ± 0.08 | 0.18 ± 0.05 |
| **FootProxP2_L** | 0.32 ± 0.09 | 0.22 ± 0.07 | 0.15 ± 0.05 |
| **FootProxP3_L** | 0.29 ± 0.08 | 0.21 ± 0.06 | 0.14 ± 0.05 |
| **FootProxP4_L** | 0.24 ± 0.07 | 0.17 ± 0.06 | 0.12 ± 0.04 |
| **FootProxP5_L** | 0.23 ± 0.07 | 0.17 ± 0.06 | 0.12 ± 0.04 |
| **FootMidP2_L** | 0.17 ± 0.10 | 0.10 ± 0.08 | 0.10 ± 0.08 |
| **FootMidP3_L** | 0.17 ± 0.10 | 0.08 ± 0.06 | 0.04 ± 0.03 |
| **FootMidP4_L** | 0.09 ± 0.06 | 0.09 ± 0.06 | 0.05 ± 0.04 |
| **FootMidP5_L** | 0.07 ± 0.05 | 0.07 ± 0.05 | 0.04 ± 0.03 |
| **FootDistP1_L** | 0.26 ± 0.09 | 0.19 ± 0.06 | 0.14 ± 0.04 |
| **FootDistP2_L** | 0.14 ± 0.10 | 0.09 ± 0.08 | 0.06 ± 0.06 |
| **FootDistP3_L** | 0.14 ± 0.09 | 0.07 ± 0.07 | 0.06 ± 0.06 |
| **FootDistP4_L** | 0.13 ± 0.09 | 0.10 ± 0.07 | 0.06 ± 0.05 |
| **FootDistP5_L** | 0.15 ± 0.10 | 0.11 ± 0.08 | 0.07 ± 0.05 |
| **FootSesaMed_L** | 0.15 ± 0.08 | 0.11 ± 0.06 | 0.08 ± 0.05 |
| **FootSesaLat_L** | 0.13 ± 0.08 | 0.09 ± 0.06 | 0.06 ± 0.04 |

### B.2 Male SSMs

A complete overview of the mean and standard deviation of the accuracy error for each structure for the individual-bone SSMs and full-body skeleton SSM retaining 80%, 90%, and 95% of the variance in the male SSM.

|  | **80% variance [mm]** | **90% variance [mm]** | **95% variance [mm]** |
|---|---|---|---|
| **Full body skeleton** | 14.58 ± 4.92 | 10.35 ± 4.56 | 7.82 ± 2.69 |
| **Head** | 1.58 ± 0.21 | 1.11 ± 0.17 | 0.79 ± 0.17 |
| **Jaw** | 1.33 ± 0.18 | 0.92 ± 0.13 | 0.66 ± 0.09 |
| **C1** | 0.69 ± 0.08 | 0.49 ± 0.08 | 0.33 ± 0.06 |
| **C2** | 0.68 ± 0.09 | 0.46 ± 0.10 | 0.33 ± 0.07 |
| **C3** | 0.61 ± 0.09 | 0.44 ± 0.07 | 0.30 ± 0.06 |
| **C4** | 0.61 ± 0.08 | 0.44 ± 0.07 | 0.29 ± 0.06 |
| **C5** | 0.66 ± 0.08 | 0.46 ± 0.08 | 0.33 ± 0.07 |
| **C6** | 0.69 ± 0.08 | 0.50 ± 0.07 | 0.35 ± 0.08 |
| **C7** | 0.72 ± 0.10 | 0.50 ± 0.09 | 0.35 ± 0.08 |
| **Clavicula_R** | 1.01 ± 0.15 | 0.73 ± 0.09 | 0.49 ± 0.10 |
| **Scapula_R** | 1.35 ± 0.19 | 0.95 ± 0.13 | 0.66 ± 0.14 |
| **Humerus_R** | 0.80 ± 0.11 | 0.56 ± 0.08 | 0.40 ± 0.10 |
| **Radius_R** | 0.61 ± 0.11 | 0.44 ± 0.08 | 0.30 ± 0.07 |
| **Ulna_R** | 0.67 ± 0.10 | 0.46 ± 0.06 | 0.32 ± 0.06 |
| **HandLuna_R** | 0.42 ± 0.09 | 0.30 ± 0.06 | 0.22 ± 0.04 |
| **HandScaphoid_R** | 0.32 ± 0.06 | 0.23 ± 0.04 | 0.15 ± 0.04 |
| **HandTriquetrum_R** | 0.22 ± 0.04 | 0.15 ± 0.04 | 0.11 ± 0.02 |
| **HandPisiform_R** | 0.23 ± 0.03 | 0.16 ± 0.03 | 0.11 ± 0.02 |
| **HandHamata_R** | 0.29 ± 0.05 | 0.21 ± 0.04 | 0.15 ± 0.03 |
| **HandCapitatum_R** | 0.32 ± 0.05 | 0.23 ± 0.04 | 0.16 ± 0.04 |
| **HandTrapezoideum_R** | 0.26 ± 0.04 | 0.18 ± 0.03 | 0.13 ± 0.03 |
| **HandTrapezium_R** | 0.26 ± 0.05 | 0.19 ± 0.04 | 0.13 ± 0.03 |
| **HandMeta1_R** | 0.38 ± 0.05 | 0.28 ± 0.04 | 0.19 ± 0.04 |
| **HandMeta2_R** | 0.52 ± 0.07 | 0.36 ± 0.05 | 0.25 ± 0.05 |
| **HandMeta3_R** | 0.60 ± 0.10 | 0.43 ± 0.07 | 0.31 ± 0.05 |
| **HandMeta4_R** | 0.58 ± 0.09 | 0.41 ± 0.06 | 0.29 ± 0.05 |
| **HandMeta5_R** | 0.60 ± 0.10 | 0.41 ± 0.06 | 0.28 ± 0.05 |
| **HandProxP1_R** | 0.32 ± 0.04 | 0.22 ± 0.04 | 0.15 ± 0.03 |
| **HandProxP2_R** | 0.36 ± 0.05 | 0.26 ± 0.04 | 0.18 ± 0.04 |
| **HandProxP3_R** | 0.44 ± 0.05 | 0.32 ± 0.05 | 0.23 ± 0.04 |
| **HandProxP4_R** | 0.44 ± 0.08 | 0.31 ± 0.06 | 0.22 ± 0.04 |
| **HandProxP5_R** | 0.42 ± 0.06 | 0.31 ± 0.05 | 0.22 ± 0.04 |
| **HandMidP2_R** | 0.19 ± 0.04 | 0.14 ± 0.03 | 0.10 ± 0.02 |
| **HandMidP3_R** | 0.22 ± 0.06 | 0.15 ± 0.05 | 0.11 ± 0.03 |
| **HandMidP4_R** | 0.24 ± 0.05 | 0.17 ± 0.04 | 0.12 ± 0.03 |
| **HandMidP5_R** | 0.19 ± 0.03 | 0.14 ± 0.03 | 0.09 ± 0.02 |
| **HandDistP1_R** | 0.19 ± 0.04 | 0.13 ± 0.03 | 0.09 ± 0.02 |
| **HandDistP2_R** | 0.11 ± 0.08 | 0.02 ± 0.02 | 0.02 ± 0.02 |
| **HandDistP3_R** | 0.26 ± 0.08 | 0.18 ± 0.05 | 0.13 ± 0.04 |
| **HandDistP4_R** | 0.26 ± 0.07 | 0.19 ± 0.05 | 0.13 ± 0.03 |
| **HandDistP5_R** | 0.02 ± 0.02 | 0.02 ± 0.02 | 0.02 ± 0.02 |
| **Clavicula_L** | 1.08 ± 0.22 | 0.78 ± 0.14 | 0.55 ± 0.11 |
| **Scapula_L** | 1.46 ± 0.21 | 1.00 ± 0.17 | 0.71 ± 0.15 |
| **Humerus_L** | 0.78 ± 0.12 | 0.55 ± 0.11 | 0.39 ± 0.10 |
| **Radius_L** | 0.57 ± 0.08 | 0.40 ± 0.06 | 0.28 ± 0.05 |
| **Ulna_L** | 0.68 ± 0.11 | 0.48 ± 0.08 | 0.33 ± 0.08 |
| **HandLuna_L** | 0.35 ± 0.08 | 0.26 ± 0.05 | 0.18 ± 0.04 |
| **HandScaphoid_L** | 0.30 ± 0.06 | 0.21 ± 0.05 | 0.16 ± 0.03 |
| **HandTriquetrum_L** | 0.21 ± 0.05 | 0.15 ± 0.04 | 0.11 ± 0.03 |
| **HandPisiform_L** | 0.25 ± 0.03 | 0.18 ± 0.02 | 0.12 ± 0.02 |
| **HandHamata_L** | 0.28 ± 0.06 | 0.20 ± 0.04 | 0.14 ± 0.03 |
| **HandCapitatum_L** | 0.25 ± 0.04 | 0.17 ± 0.03 | 0.12 ± 0.03 |
| **HandTrapezoideum_L** | 0.22 ± 0.03 | 0.16 ± 0.03 | 0.11 ± 0.02 |
| **HandTrapezium_L** | 0.22 ± 0.04 | 0.15 ± 0.03 | 0.11 ± 0.03 |
| **HandMeta1_L** | 0.40 ± 0.06 | 0.28 ± 0.04 | 0.19 ± 0.03 |
| **HandMeta2_L** | 0.51 ± 0.07 | 0.36 ± 0.06 | 0.25 ± 0.05 |
| **HandMeta3_L** | 0.66 ± 0.13 | 0.46 ± 0.06 | 0.32 ± 0.05 |
| **HandMeta4_L** | 0.49 ± 0.07 | 0.35 ± 0.06 | 0.25 ± 0.04 |
| **HandMeta5_L** | 0.53 ± 0.07 | 0.38 ± 0.06 | 0.27 ± 0.05 |
| **HandProxP1_L** | 0.30 ± 0.04 | 0.21 ± 0.03 | 0.15 ± 0.03 |
| **HandProxP2_L** | 0.41 ± 0.06 | 0.30 ± 0.04 | 0.21 ± 0.04 |
| **HandProxP3_L** | 0.46 ± 0.07 | 0.32 ± 0.04 | 0.23 ± 0.04 |
| **HandProxP4_L** | 0.53 ± 0.09 | 0.37 ± 0.06 | 0.27 ± 0.06 |
| **HandProxP5_L** | 0.44 ± 0.07 | 0.30 ± 0.04 | 0.22 ± 0.04 |
| **HandMidP2_L** | 0.25 ± 0.06 | 0.18 ± 0.04 | 0.13 ± 0.03 |
| **HandMidP3_L** | 0.26 ± 0.05 | 0.19 ± 0.04 | 0.13 ± 0.03 |
| **HandMidP4_L** | 0.33 ± 0.07 | 0.24 ± 0.05 | 0.16 ± 0.04 |
| **HandMidP5_L** | 0.20 ± 0.05 | 0.14 ± 0.04 | 0.10 ± 0.03 |
| **HandDistP1_L** | 0.29 ± 0.06 | 0.20 ± 0.05 | 0.14 ± 0.03 |
| **HandDistP2_L** | 0.10 ± 0.08 | 0.10 ± 0.08 | 0.05 ± 0.05 |
| **HandDistP3_L** | 0.21 ± 0.04 | 0.15 ± 0.03 | 0.10 ± 0.02 |
| **HandDistP4_L** | 0.23 ± 0.07 | 0.17 ± 0.05 | 0.12 ± 0.03 |
| **HandDistP5_L** | 0.10 ± 0.07 | 0.02 ± 0.01 | 0.02 ± 0.01 |
| **Rib1_R** | 1.20 ± 0.22 | 0.86 ± 0.14 | 0.62 ± 0.08 |
| **Rib2_R** | 1.19 ± 0.20 | 0.85 ± 0.14 | 0.59 ± 0.09 |
| **Rib3_R** | 1.23 ± 0.22 | 0.86 ± 0.16 | 0.62 ± 0.11 |
| **Rib4_R** | 1.33 ± 0.29 | 0.95 ± 0.17 | 0.68 ± 0.11 |
| **Rib5_R** | 1.36 ± 0.33 | 0.95 ± 0.16 | 0.69 ± 0.11 |
| **Rib6_R** | 1.30 ± 0.30 | 0.99 ± 0.19 | 0.73 ± 0.11 |
| **Rib7_R** | 1.36 ± 0.30 | 1.05 ± 0.17 | 0.73 ± 0.12 |
| **Rib8_R** | 1.40 ± 0.36 | 1.03 ± 0.19 | 0.71 ± 0.11 |
| **Rib9_R** | 1.22 ± 0.26 | 0.91 ± 0.13 | 0.66 ± 0.09 |
| **Rib10_R** | 1.26 ± 0.25 | 0.94 ± 0.17 | 0.67 ± 0.11 |
| **Rib11_R** | 1.17 ± 0.29 | 0.81 ± 0.14 | 0.58 ± 0.11 |
| **Rib12_R** | 1.29 ± 0.35 | 0.91 ± 0.20 | 0.62 ± 0.12 |
| **Rib1_L** | 1.17 ± 0.24 | 0.84 ± 0.15 | 0.59 ± 0.10 |
| **Rib2_L** | 1.17 ± 0.20 | 0.85 ± 0.13 | 0.59 ± 0.09 |
| **Rib3_L** | 1.28 ± 0.21 | 0.90 ± 0.11 | 0.62 ± 0.09 |
| **Rib4_L** | 1.32 ± 0.33 | 0.94 ± 0.17 | 0.67 ± 0.10 |
| **Rib5_L** | 1.28 ± 0.33 | 1.02 ± 0.20 | 0.70 ± 0.10 |
| **Rib6_L** | 1.28 ± 0.27 | 0.98 ± 0.20 | 0.70 ± 0.10 |
| **Rib7_L** | 1.38 ± 0.28 | 1.08 ± 0.16 | 0.74 ± 0.11 |
| **Rib8_L** | 1.29 ± 0.25 | 0.95 ± 0.17 | 0.68 ± 0.10 |
| **Rib9_L** | 1.19 ± 0.21 | 0.89 ± 0.14 | 0.62 ± 0.07 |
| **Rib10_L** | 1.22 ± 0.26 | 0.91 ± 0.17 | 0.63 ± 0.11 |
| **Rib11_L** | 1.05 ± 0.26 | 0.80 ± 0.12 | 0.55 ± 0.07 |
| **Rib12_L** | 1.30 ± 0.44 | 0.90 ± 0.20 | 0.67 ± 0.12 |
| **Sternum** | 1.51 ± 0.26 | 1.05 ± 0.14 | 0.75 ± 0.13 |
| **T1** | 0.71 ± 0.09 | 0.51 ± 0.07 | 0.36 ± 0.06 |
| **T2** | 0.73 ± 0.08 | 0.53 ± 0.09 | 0.37 ± 0.07 |
| **T3** | 0.71 ± 0.06 | 0.52 ± 0.07 | 0.35 ± 0.07 |
| **T4** | 0.77 ± 0.09 | 0.54 ± 0.07 | 0.38 ± 0.07 |
| **T5** | 0.81 ± 0.09 | 0.57 ± 0.07 | 0.39 ± 0.07 |
| **T6** | 0.73 ± 0.07 | 0.52 ± 0.08 | 0.36 ± 0.08 |
| **T7** | 0.75 ± 0.09 | 0.52 ± 0.08 | 0.37 ± 0.07 |
| **T8** | 0.74 ± 0.09 | 0.52 ± 0.07 | 0.36 ± 0.06 |
| **T9** | 0.72 ± 0.08 | 0.51 ± 0.08 | 0.35 ± 0.06 |
| **T10** | 0.74 ± 0.07 | 0.52 ± 0.08 | 0.38 ± 0.07 |
| **T11** | 0.85 ± 0.09 | 0.60 ± 0.08 | 0.43 ± 0.08 |
| **T12** | 0.93 ± 0.11 | 0.65 ± 0.12 | 0.46 ± 0.10 |
| **L1** | 0.84 ± 0.12 | 0.60 ± 0.11 | 0.42 ± 0.09 |
| **L2** | 0.83 ± 0.11 | 0.58 ± 0.11 | 0.40 ± 0.10 |
| **L3** | 0.85 ± 0.11 | 0.60 ± 0.10 | 0.43 ± 0.09 |
| **L4** | 0.93 ± 0.12 | 0.66 ± 0.10 | 0.46 ± 0.09 |
| **L5** | 1.04 ± 0.12 | 0.73 ± 0.11 | 0.50 ± 0.13 |
| **Sacrum** | 1.55 ± 0.18 | 1.06 ± 0.16 | 0.75 ± 0.16 |
| **Pelvis_R** | 1.51 ± 0.14 | 1.06 ± 0.22 | 0.74 ± 0.19 |
| **Femur_R** | 1.67 ± 0.32 | 1.21 ± 0.14 | 0.85 ± 0.14 |
| **Patella_R** | 0.40 ± 0.04 | 0.27 ± 0.05 | 0.19 ± 0.04 |
| **Tibia_R** | 0.94 ± 0.15 | 0.66 ± 0.14 | 0.44 ± 0.14 |
| **Fibula_R** | 0.83 ± 0.15 | 0.60 ± 0.11 | 0.42 ± 0.09 |
| **Tal_R** | 0.62 ± 0.12 | 0.44 ± 0.09 | 0.31 ± 0.08 |
| **Cal_R** | 0.82 ± 0.12 | 0.59 ± 0.10 | 0.39 ± 0.10 |
| **Nav_R** | 0.49 ± 0.08 | 0.36 ± 0.06 | 0.25 ± 0.04 |
| **MedCun_R** | 0.33 ± 0.05 | 0.24 ± 0.05 | 0.16 ± 0.04 |
| **InterCun_R** | 0.36 ± 0.04 | 0.25 ± 0.04 | 0.18 ± 0.03 |
| **LatCun_R** | 0.31 ± 0.05 | 0.22 ± 0.04 | 0.16 ± 0.04 |
| **Cub_R** | 0.43 ± 0.06 | 0.31 ± 0.04 | 0.21 ± 0.04 |
| **FootMeta1_R** | 0.43 ± 0.08 | 0.32 ± 0.05 | 0.22 ± 0.04 |
| **FootMeta2_R** | 0.50 ± 0.09 | 0.36 ± 0.05 | 0.25 ± 0.04 |
| **FootMeta3_R** | 0.42 ± 0.07 | 0.29 ± 0.05 | 0.21 ± 0.03 |
| **FootMeta4_R** | 0.45 ± 0.07 | 0.32 ± 0.06 | 0.23 ± 0.04 |
| **FootMeta5_R** | 0.47 ± 0.08 | 0.34 ± 0.05 | 0.23 ± 0.04 |
| **FootProxP1_R** | 0.35 ± 0.09 | 0.26 ± 0.08 | 0.17 ± 0.05 |
| **FootProxP2_R** | 0.31 ± 0.07 | 0.22 ± 0.05 | 0.15 ± 0.04 |
| **FootProxP3_R** | 0.33 ± 0.09 | 0.23 ± 0.05 | 0.16 ± 0.04 |
| **FootProxP4_R** | 0.32 ± 0.07 | 0.21 ± 0.04 | 0.15 ± 0.04 |
| **FootProxP5_R** | 0.28 ± 0.07 | 0.19 ± 0.04 | 0.13 ± 0.03 |
| **FootMidP2_R** | 0.19 ± 0.10 | 0.08 ± 0.06 | 0.08 ± 0.06 |
| **FootMidP3_R** | 0.22 ± 0.11 | 0.11 ± 0.10 | 0.06 ± 0.06 |
| **FootMidP4_R** | 0.10 ± 0.08 | 0.10 ± 0.08 | 0.05 ± 0.04 |
| **FootMidP5_R** | 0.07 ± 0.04 | 0.07 ± 0.04 | 0.04 ± 0.02 |
| **FootDistP1_R** | 0.32 ± 0.09 | 0.23 ± 0.06 | 0.17 ± 0.04 |
| **FootDistP2_R** | 0.24 ± 0.13 | 0.15 ± 0.11 | 0.09 ± 0.07 |
| **FootDistP3_R** | 0.14 ± 0.08 | 0.10 ± 0.07 | 0.07 ± 0.06 |
| **FootDistP4_R** | 0.11 ± 0.07 | 0.07 ± 0.04 | 0.05 ± 0.03 |
| **FootDistP5_R** | 0.16 ± 0.10 | 0.10 ± 0.07 | 0.06 ± 0.05 |
| **FootSesaMed_R** | 0.17 ± 0.08 | 0.13 ± 0.06 | 0.09 ± 0.04 |
| **FootSesaLat_R** | 0.17 ± 0.08 | 0.13 ± 0.06 | 0.09 ± 0.04 |
| **Pelvis_L** | 1.54 ± 0.23 | 1.06 ± 0.22 | 0.71 ± 0.23 |
| **Femur_L** | 1.78 ± 0.29 | 1.26 ± 0.20 | 0.91 ± 0.17 |
| **Patella_L** | 0.41 ± 0.05 | 0.28 ± 0.05 | 0.20 ± 0.05 |
| **Tibia_L** | 0.97 ± 0.15 | 0.70 ± 0.14 | 0.47 ± 0.16 |
| **Fibula_L** | 0.74 ± 0.10 | 0.52 ± 0.07 | 0.37 ± 0.07 |
| **Tal_L** | 0.55 ± 0.09 | 0.38 ± 0.08 | 0.26 ± 0.07 |
| **Cal_L** | 0.86 ± 0.11 | 0.59 ± 0.10 | 0.42 ± 0.08 |
| **Nav_L** | 0.48 ± 0.07 | 0.34 ± 0.05 | 0.24 ± 0.04 |
| **MedCun_L** | 0.35 ± 0.04 | 0.24 ± 0.04 | 0.17 ± 0.04 |
| **InterCun_L** | 0.36 ± 0.04 | 0.25 ± 0.04 | 0.18 ± 0.03 |
| **LatCun_L** | 0.30 ± 0.03 | 0.22 ± 0.03 | 0.15 ± 0.03 |
| **Cub_L** | 0.45 ± 0.07 | 0.32 ± 0.06 | 0.22 ± 0.04 |
| **FootMeta1_L** | 0.45 ± 0.07 | 0.31 ± 0.04 | 0.22 ± 0.03 |
| **FootMeta2_L** | 0.48 ± 0.08 | 0.34 ± 0.05 | 0.23 ± 0.04 |
| **FootMeta3_L** | 0.42 ± 0.07 | 0.30 ± 0.05 | 0.21 ± 0.04 |
| **FootMeta4_L** | 0.46 ± 0.06 | 0.31 ± 0.05 | 0.23 ± 0.04 |
| **FootMeta5_L** | 0.49 ± 0.11 | 0.35 ± 0.06 | 0.24 ± 0.05 |
| **FootProxP1_L** | 0.35 ± 0.10 | 0.24 ± 0.07 | 0.18 ± 0.05 |
| **FootProxP2_L** | 0.32 ± 0.07 | 0.24 ± 0.06 | 0.17 ± 0.04 |
| **FootProxP3_L** | 0.30 ± 0.07 | 0.21 ± 0.04 | 0.15 ± 0.04 |
| **FootProxP4_L** | 0.32 ± 0.08 | 0.24 ± 0.06 | 0.17 ± 0.04 |
| **FootProxP5_L** | 0.26 ± 0.07 | 0.18 ± 0.05 | 0.13 ± 0.03 |
| **FootMidP2_L** | 0.20 ± 0.11 | 0.13 ± 0.08 | 0.06 ± 0.06 |
| **FootMidP3_L** | 0.24 ± 0.15 | 0.11 ± 0.09 | 0.11 ± 0.09 |
| **FootMidP4_L** | 0.09 ± 0.06 | 0.09 ± 0.06 | 0.05 ± 0.04 |
| **FootMidP5_L** | 0.07 ± 0.04 | 0.07 ± 0.04 | 0.04 ± 0.03 |
| **FootDistP1_L** | 0.30 ± 0.08 | 0.21 ± 0.05 | 0.15 ± 0.04 |
| **FootDistP2_L** | 0.16 ± 0.11 | 0.13 ± 0.09 | 0.08 ± 0.07 |
| **FootDistP3_L** | 0.13 ± 0.08 | 0.08 ± 0.07 | 0.05 ± 0.04 |
| **FootDistP4_L** | 0.10 ± 0.05 | 0.07 ± 0.04 | 0.05 ± 0.03 |
| **FootDistP5_L** | 0.16 ± 0.12 | 0.12 ± 0.07 | 0.07 ± 0.04 |
| **FootSesaMed_L** | 0.18 ± 0.08 | 0.12 ± 0.06 | 0.09 ± 0.04 |
| **FootSesaLat_L** | 0.18 ± 0.09 | 0.12 ± 0.06 | 0.09 ± 0.05 |

### B.3 Female SSMs

A complete overview of the mean and standard deviation of the accuracy error for each structure for the individual-bone SSMs and full-body skeleton SSM retaining 80%, 90%, and 95% of the variance in the female SSM.

|  | **80% variance [mm]** | **90% variance [mm]** | **95% variance [mm]** |
|---|---|---|---|
| **Full body skeleton** | 13.62 ± 3.39 | 9.77 ± 5.72 | 6.83 ± 1.59 |
| **Head** | 1.49 ± 0.19 | 1.03 ± 0.16 | 0.71 ± 0.15 |
| **Jaw** | 1.04 ± 0.15 | 0.76 ± 0.11 | 0.51 ± 0.07 |
| **C1** | 0.67 ± 0.08 | 0.46 ± 0.07 | 0.33 ± 0.07 |
| **C2** | 0.60 ± 0.07 | 0.42 ± 0.06 | 0.29 ± 0.06 |
| **C3** | 0.53 ± 0.05 | 0.38 ± 0.06 | 0.27 ± 0.05 |
| **C4** | 0.56 ± 0.06 | 0.38 ± 0.05 | 0.27 ± 0.05 |
| **C5** | 0.61 ± 0.07 | 0.41 ± 0.06 | 0.30 ± 0.06 |
| **C6** | 0.68 ± 0.08 | 0.49 ± 0.08 | 0.33 ± 0.07 |
| **C7** | 0.64 ± 0.06 | 0.46 ± 0.07 | 0.32 ± 0.07 |
| **Clavicula_R** | 0.88 ± 0.12 | 0.61 ± 0.08 | 0.42 ± 0.08 |
| **Scapula_R** | 1.10 ± 0.16 | 0.81 ± 0.11 | 0.55 ± 0.11 |
| **Humerus_R** | 0.62 ± 0.10 | 0.46 ± 0.07 | 0.32 ± 0.07 |
| **Radius_R** | 0.49 ± 0.08 | 0.35 ± 0.05 | 0.24 ± 0.06 |
| **Ulna_R** | 0.64 ± 0.12 | 0.46 ± 0.09 | 0.33 ± 0.07 |
| **HandLuna_R** | 0.22 ± 0.05 | 0.16 ± 0.03 | 0.11 ± 0.03 |
| **HandScaphoid_R** | 0.30 ± 0.05 | 0.21 ± 0.05 | 0.15 ± 0.03 |
| **HandTriquetrum_R** | 0.23 ± 0.05 | 0.16 ± 0.03 | 0.11 ± 0.03 |
| **HandPisiform_R** | 0.23 ± 0.04 | 0.16 ± 0.03 | 0.11 ± 0.02 |
| **HandHamata_R** | 0.25 ± 0.05 | 0.18 ± 0.04 | 0.12 ± 0.04 |
| **HandCapitatum_R** | 0.26 ± 0.04 | 0.19 ± 0.04 | 0.13 ± 0.03 |
| **HandTrapezoideum_R** | 0.26 ± 0.04 | 0.18 ± 0.03 | 0.13 ± 0.03 |
| **HandTrapezium_R** | 0.22 ± 0.04 | 0.16 ± 0.03 | 0.11 ± 0.03 |
| **HandMeta1_R** | 0.40 ± 0.05 | 0.28 ± 0.04 | 0.19 ± 0.04 |
| **HandMeta2_R** | 0.49 ± 0.08 | 0.35 ± 0.05 | 0.24 ± 0.04 |
| **HandMeta3_R** | 0.54 ± 0.09 | 0.39 ± 0.07 | 0.26 ± 0.05 |
| **HandMeta4_R** | 0.54 ± 0.10 | 0.38 ± 0.06 | 0.27 ± 0.05 |
| **HandMeta5_R** | 0.52 ± 0.08 | 0.36 ± 0.05 | 0.26 ± 0.04 |
| **HandProxP1_R** | 0.30 ± 0.04 | 0.21 ± 0.03 | 0.15 ± 0.03 |
| **HandProxP2_R** | 0.38 ± 0.05 | 0.27 ± 0.04 | 0.19 ± 0.03 |
| **HandProxP3_R** | 0.41 ± 0.07 | 0.29 ± 0.05 | 0.20 ± 0.04 |
| **HandProxP4_R** | 0.44 ± 0.07 | 0.31 ± 0.05 | 0.22 ± 0.04 |
| **HandProxP5_R** | 0.44 ± 0.07 | 0.31 ± 0.04 | 0.22 ± 0.03 |
| **HandMidP2_R** | 0.21 ± 0.06 | 0.15 ± 0.05 | 0.11 ± 0.03 |
| **HandMidP3_R** | 0.25 ± 0.07 | 0.18 ± 0.05 | 0.13 ± 0.04 |
| **HandMidP4_R** | 0.26 ± 0.07 | 0.19 ± 0.05 | 0.13 ± 0.04 |
| **HandMidP5_R** | 0.23 ± 0.07 | 0.16 ± 0.05 | 0.11 ± 0.04 |
| **HandDistP1_R** | 0.24 ± 0.05 | 0.17 ± 0.04 | 0.11 ± 0.02 |
| **HandDistP2_R** | 0.09 ± 0.08 | 0.02 ± 0.01 | 0.02 ± 0.01 |
| **HandDistP3_R** | 0.25 ± 0.08 | 0.18 ± 0.05 | 0.13 ± 0.04 |
| **HandDistP4_R** | 0.27 ± 0.08 | 0.19 ± 0.05 | 0.14 ± 0.04 |
| **HandDistP5_R** | 0.17 ± 0.09 | 0.08 ± 0.07 | 0.08 ± 0.07 |
| **Clavicula_L** | 0.88 ± 0.12 | 0.61 ± 0.09 | 0.43 ± 0.07 |
| **Scapula_L** | 1.14 ± 0.13 | 0.83 ± 0.09 | 0.58 ± 0.11 |
| **Humerus_L** | 0.64 ± 0.08 | 0.44 ± 0.06 | 0.31 ± 0.07 |
| **Radius_L** | 0.48 ± 0.07 | 0.34 ± 0.06 | 0.24 ± 0.05 |
| **Ulna_L** | 0.59 ± 0.08 | 0.40 ± 0.06 | 0.29 ± 0.06 |
| **HandLuna_L** | 0.28 ± 0.07 | 0.20 ± 0.04 | 0.14 ± 0.03 |
| **HandScaphoid_L** | 0.27 ± 0.06 | 0.19 ± 0.04 | 0.13 ± 0.04 |
| **HandTriquetrum_L** | 0.24 ± 0.06 | 0.16 ± 0.04 | 0.12 ± 0.03 |
| **HandPisiform_L** | 0.23 ± 0.04 | 0.16 ± 0.03 | 0.11 ± 0.03 |
| **HandHamata_L** | 0.25 ± 0.04 | 0.18 ± 0.03 | 0.13 ± 0.03 |
| **HandCapitatum_L** | 0.25 ± 0.04 | 0.18 ± 0.04 | 0.12 ± 0.04 |
| **HandTrapezoideum_L** | 0.24 ± 0.05 | 0.17 ± 0.04 | 0.12 ± 0.03 |
| **HandTrapezium_L** | 0.22 ± 0.05 | 0.15 ± 0.03 | 0.11 ± 0.03 |
| **HandMeta1_L** | 0.40 ± 0.06 | 0.28 ± 0.05 | 0.19 ± 0.04 |
| **HandMeta2_L** | 0.50 ± 0.06 | 0.34 ± 0.06 | 0.24 ± 0.05 |
| **HandMeta3_L** | 0.59 ± 0.10 | 0.41 ± 0.05 | 0.29 ± 0.06 |
| **HandMeta4_L** | 0.53 ± 0.07 | 0.39 ± 0.06 | 0.26 ± 0.04 |
| **HandMeta5_L** | 0.50 ± 0.09 | 0.37 ± 0.05 | 0.25 ± 0.04 |
| **HandProxP1_L** | 0.32 ± 0.05 | 0.23 ± 0.04 | 0.16 ± 0.03 |
| **HandProxP2_L** | 0.42 ± 0.06 | 0.29 ± 0.05 | 0.20 ± 0.04 |
| **HandProxP3_L** | 0.41 ± 0.06 | 0.30 ± 0.03 | 0.21 ± 0.03 |
| **HandProxP4_L** | 0.48 ± 0.07 | 0.34 ± 0.06 | 0.24 ± 0.04 |
| **HandProxP5_L** | 0.44 ± 0.05 | 0.31 ± 0.05 | 0.22 ± 0.04 |
| **HandMidP2_L** | 0.24 ± 0.06 | 0.17 ± 0.05 | 0.12 ± 0.03 |
| **HandMidP3_L** | 0.25 ± 0.07 | 0.17 ± 0.05 | 0.12 ± 0.03 |
| **HandMidP4_L** | 0.26 ± 0.08 | 0.17 ± 0.06 | 0.13 ± 0.04 |
| **HandMidP5_L** | 0.20 ± 0.05 | 0.14 ± 0.04 | 0.10 ± 0.03 |
| **HandDistP1_L** | 0.28 ± 0.06 | 0.19 ± 0.04 | 0.14 ± 0.03 |
| **HandDistP2_L** | 0.13 ± 0.09 | 0.05 ± 0.04 | 0.05 ± 0.04 |
| **HandDistP3_L** | 0.24 ± 0.07 | 0.17 ± 0.04 | 0.11 ± 0.03 |
| **HandDistP4_L** | 0.27 ± 0.11 | 0.20 ± 0.08 | 0.13 ± 0.05 |
| **HandDistP5_L** | 0.12 ± 0.07 | 0.03 ± 0.02 | 0.03 ± 0.02 |
| **Rib1_R** | 0.87 ± 0.18 | 0.62 ± 0.09 | 0.45 ± 0.08 |
| **Rib2_R** | 1.13 ± 0.23 | 0.79 ± 0.14 | 0.56 ± 0.11 |
| **Rib3_R** | 1.18 ± 0.21 | 0.85 ± 0.14 | 0.59 ± 0.09 |
| **Rib4_R** | 1.18 ± 0.22 | 0.83 ± 0.14 | 0.59 ± 0.08 |
| **Rib5_R** | 1.10 ± 0.19 | 0.89 ± 0.13 | 0.62 ± 0.08 |
| **Rib6_R** | 1.28 ± 0.43 | 0.91 ± 0.21 | 0.68 ± 0.14 |
| **Rib7_R** | 1.26 ± 0.39 | 0.95 ± 0.20 | 0.68 ± 0.11 |
| **Rib8_R** | 1.27 ± 0.36 | 0.90 ± 0.18 | 0.67 ± 0.11 |
| **Rib9_R** | 1.07 ± 0.27 | 0.78 ± 0.13 | 0.56 ± 0.09 |
| **Rib10_R** | 0.90 ± 0.20 | 0.70 ± 0.13 | 0.50 ± 0.09 |
| **Rib11_R** | 0.79 ± 0.13 | 0.58 ± 0.09 | 0.41 ± 0.06 |
| **Rib12_R** | 0.98 ± 0.29 | 0.77 ± 0.17 | 0.53 ± 0.10 |
| **Rib1_L** | 0.97 ± 0.18 | 0.69 ± 0.12 | 0.51 ± 0.07 |
| **Rib2_L** | 1.08 ± 0.19 | 0.76 ± 0.13 | 0.56 ± 0.11 |
| **Rib3_L** | 1.19 ± 0.27 | 0.82 ± 0.13 | 0.57 ± 0.09 |
| **Rib4_L** | 1.18 ± 0.23 | 0.84 ± 0.14 | 0.62 ± 0.10 |
| **Rib5_L** | 1.29 ± 0.40 | 0.93 ± 0.17 | 0.68 ± 0.11 |
| **Rib6_L** | 1.19 ± 0.38 | 0.97 ± 0.22 | 0.67 ± 0.10 |
| **Rib7_L** | 1.19 ± 0.31 | 0.96 ± 0.18 | 0.70 ± 0.11 |
| **Rib8_L** | 1.27 ± 0.29 | 0.93 ± 0.15 | 0.66 ± 0.10 |
| **Rib9_L** | 1.07 ± 0.19 | 0.80 ± 0.13 | 0.59 ± 0.08 |
| **Rib10_L** | 0.94 ± 0.19 | 0.66 ± 0.11 | 0.46 ± 0.06 |
| **Rib11_L** | 0.86 ± 0.17 | 0.61 ± 0.08 | 0.44 ± 0.06 |
| **Rib12_L** | 0.71 ± 0.24 | 0.53 ± 0.13 | 0.38 ± 0.08 |
| **Sternum** | 1.25 ± 0.23 | 0.92 ± 0.14 | 0.63 ± 0.11 |
| **T1** | 0.66 ± 0.09 | 0.46 ± 0.08 | 0.33 ± 0.06 |
| **T2** | 0.66 ± 0.08 | 0.45 ± 0.07 | 0.33 ± 0.06 |
| **T3** | 0.64 ± 0.08 | 0.44 ± 0.07 | 0.31 ± 0.05 |
| **T4** | 0.65 ± 0.08 | 0.45 ± 0.07 | 0.32 ± 0.06 |
| **T5** | 0.61 ± 0.07 | 0.43 ± 0.05 | 0.29 ± 0.05 |
| **T6** | 0.61 ± 0.07 | 0.43 ± 0.06 | 0.30 ± 0.05 |
| **T7** | 0.59 ± 0.08 | 0.42 ± 0.06 | 0.29 ± 0.06 |
| **T8** | 0.59 ± 0.06 | 0.42 ± 0.06 | 0.29 ± 0.06 |
| **T9** | 0.59 ± 0.06 | 0.41 ± 0.06 | 0.29 ± 0.06 |
| **T10** | 0.64 ± 0.09 | 0.45 ± 0.06 | 0.31 ± 0.07 |
| **T11** | 0.70 ± 0.08 | 0.49 ± 0.08 | 0.34 ± 0.07 |
| **T12** | 0.75 ± 0.08 | 0.53 ± 0.08 | 0.38 ± 0.07 |
| **L1** | 0.71 ± 0.08 | 0.50 ± 0.08 | 0.36 ± 0.07 |
| **L2** | 0.67 ± 0.08 | 0.46 ± 0.08 | 0.33 ± 0.07 |
| **L3** | 0.74 ± 0.08 | 0.51 ± 0.08 | 0.36 ± 0.08 |
| **L4** | 0.82 ± 0.09 | 0.56 ± 0.08 | 0.39 ± 0.07 |
| **L5** | 1.03 ± 0.17 | 0.76 ± 0.14 | 0.52 ± 0.14 |
| **Sacrum** | 1.45 ± 0.20 | 1.06 ± 0.20 | 0.72 ± 0.17 |
| **Pelvis_R** | 1.45 ± 0.20 | 1.03 ± 0.18 | 0.72 ± 0.19 |
| **Femur_R** | 1.31 ± 0.20 | 0.98 ± 0.13 | 0.69 ± 0.12 |
| **Patella_R** | 0.33 ± 0.05 | 0.23 ± 0.04 | 0.17 ± 0.03 |
| **Tibia_R** | 0.76 ± 0.12 | 0.53 ± 0.08 | 0.38 ± 0.09 |
| **Fibula_R** | 0.59 ± 0.09 | 0.42 ± 0.05 | 0.29 ± 0.06 |
| **FootMeta4_L** | 0.38 ± 0.07 | 0.27 ± 0.04 | 0.18 ± 0.04 |
| **FootMeta5_L** | 0.37 ± 0.05 | 0.26 ± 0.04 | 0.19 ± 0.04 |
| **FootProxP1_L** | 0.38 ± 0.10 | 0.27 ± 0.06 | 0.18 ± 0.05 |
| **FootProxP2_L** | 0.30 ± 0.08 | 0.22 ± 0.06 | 0.16 ± 0.05 |
| **FootProxP3_L** | 0.31 ± 0.08 | 0.20 ± 0.06 | 0.15 ± 0.04 |
| **FootProxP4_L** | 0.23 ± 0.06 | 0.16 ± 0.04 | 0.11 ± 0.02 |
| **FootProxP5_L** | 0.21 ± 0.06 | 0.16 ± 0.04 | 0.11 ± 0.03 |
| **FootMidP2_L** | 0.15 ± 0.08 | 0.15 ± 0.08 | 0.08 ± 0.06 |
| **FootMidP3_L** | 0.15 ± 0.10 | 0.09 ± 0.06 | 0.04 ± 0.03 |
| **FootMidP4_L** | 0.08 ± 0.06 | 0.08 ± 0.06 | 0.05 ± 0.05 |
| **FootMidP5_L** | 0.07 ± 0.05 | 0.07 ± 0.05 | 0.04 ± 0.03 |
| **FootDistP1_L** | 0.25 ± 0.08 | 0.18 ± 0.06 | 0.13 ± 0.03 |
| **FootDistP2_L** | 0.14 ± 0.09 | 0.09 ± 0.06 | 0.06 ± 0.05 |
| **FootDistP3_L** | 0.12 ± 0.09 | 0.08 ± 0.08 | 0.05 ± 0.04 |
| **FootDistP4_L** | 0.13 ± 0.08 | 0.11 ± 0.06 | 0.06 ± 0.04 |
| **FootDistP5_L** | 0.14 ± 0.07 | 0.10 ± 0.07 | 0.06 ± 0.04 |
| **FootSesaMed_L** | 0.19 ± 0.07 | 0.15 ± 0.06 | 0.10 ± 0.05 |
| **FootSesaLat_L** | 0.13 ± 0.07 | 0.09 ± 0.05 | 0.06 ± 0.04 |

## Appendix C Generalization

### C.1 Combined male-female SSMs

A complete overview of the mean and standard deviation of the generalization error for each structure for the individual-bone SSMs and full-body skeleton SSM retaining 80%, 90%, and 95% of the variance in the combined male-female SSM.

|  | **80% variance [mm]** | **90% variance [mm]** | **95% variance [mm]** |
|---|---|---|---|
| **Full body skeleton** | 17.01 ± 2.77 | 13.28 ± 2.45 | 10.48 ± 1.04 |
| **Head** | 2.00 ± 0.45 | 1.72 ± 0.35 | 1.53 ± 0.29 |
| **Jaw** | 1.48 ± 0.36 | 1.21 ± 0.30 | 0.96 ± 0.25 |
| **C1** | 0.94 ± 0.20 | 0.80 ± 0.17 | 0.69 ± 0.15 |
| **C2** | 0.88 ± 0.19 | 0.78 ± 0.17 | 0.69 ± 0.15 |
| **C3** | 0.84 ± 0.18 | 0.73 ± 0.17 | 0.63 ± 0.15 |
| **C4** | 0.80 ± 0.16 | 0.69 ± 0.14 | 0.61 ± 0.13 |
| **C5** | 0.87 ± 0.21 | 0.74 ± 0.18 | 0.66 ± 0.16 |
| **C6** | 0.94 ± 0.19 | 0.80 ± 0.16 | 0.71 ± 0.15 |
| **C7** | 0.90 ± 0.19 | 0.78 ± 0.18 | 0.71 ± 0.16 |
| **Clavicula_R** | 1.13 ± 0.29 | 0.92 ± 0.24 | 0.79 ± 0.20 |
| **Scapula_R** | 1.63 ± 0.37 | 1.35 ± 0.29 | 1.18 ± 0.25 |
| **Humerus_R** | 0.91 ± 0.29 | 0.77 ± 0.25 | 0.67 ± 0.22 |
| **Radius_R** | 0.71 ± 0.22 | 0.59 ± 0.17 | 0.49 ± 0.14 |
| **Ulna_R** | 0.85 ± 0.37 | 0.70 ± 0.35 | 0.60 ± 0.31 |
| **HandLuna_R** | 0.37 ± 0.11 | 0.31 ± 0.11 | 0.27 ± 0.11 |
| **HandScaphoid_R** | 0.39 ± 0.14 | 0.32 ± 0.14 | 0.28 ± 0.14 |
| **HandTriquetrum_R** | 0.28 ± 0.10 | 0.24 ± 0.09 | 0.21 ± 0.09 |
| **HandPisiform_R** | 0.30 ± 0.10 | 0.26 ± 0.07 | 0.22 ± 0.06 |
| **HandHamata_R** | 0.37 ± 0.11 | 0.32 ± 0.10 | 0.29 ± 0.10 |
| **HandCapitatum_R** | 0.42 ± 0.15 | 0.34 ± 0.12 | 0.29 ± 0.12 |
| **HandTrapezoideum_R** | 0.33 ± 0.11 | 0.28 ± 0.09 | 0.24 ± 0.08 |
| **HandTrapezium_R** | 0.35 ± 0.14 | 0.29 ± 0.13 | 0.25 ± 0.12 |
| **HandMeta1_R** | 0.52 ± 0.11 | 0.45 ± 0.10 | 0.38 ± 0.09 |
| **HandMeta2_R** | 0.67 ± 0.18 | 0.56 ± 0.16 | 0.46 ± 0.14 |
| **HandMeta3_R** | 0.74 ± 0.20 | 0.59 ± 0.16 | 0.49 ± 0.13 |
| **HandMeta4_R** | 0.67 ± 0.17 | 0.55 ± 0.15 | 0.46 ± 0.12 |
| **HandMeta5_R** | 0.70 ± 0.21 | 0.57 ± 0.17 | 0.47 ± 0.13 |
| **HandProxP1_R** | 0.42 ± 0.09 | 0.37 ± 0.08 | 0.31 ± 0.07 |
| **HandProxP2_R** | 0.52 ± 0.15 | 0.44 ± 0.12 | 0.37 ± 0.10 |
| **HandProxP3_R** | 0.56 ± 0.16 | 0.47 ± 0.14 | 0.39 ± 0.13 |
| **HandProxP4_R** | 0.59 ± 0.15 | 0.48 ± 0.14 | 0.40 ± 0.11 |
| **HandProxP5_R** | 0.55 ± 0.12 | 0.46 ± 0.11 | 0.39 ± 0.09 |
| **HandMidP2_R** | 0.31 ± 0.10 | 0.27 ± 0.09 | 0.22 ± 0.08 |
| **HandMidP3_R** | 0.35 ± 0.12 | 0.30 ± 0.10 | 0.26 ± 0.09 |
| **HandMidP4_R** | 0.37 ± 0.12 | 0.30 ± 0.10 | 0.26 ± 0.09 |
| **HandMidP5_R** | 0.31 ± 0.10 | 0.26 ± 0.10 | 0.22 ± 0.09 |
| **HandDistP1_R** | 0.30 ± 0.09 | 0.22 ± 0.07 | 0.18 ± 0.07 |
| **HandDistP2_R** | 0.10 ± 0.09 | 0.01 ± 0.01 | 0.01 ± 0.01 |
| **HandDistP3_R** | 0.31 ± 0.13 | 0.27 ± 0.11 | 0.22 ± 0.09 |
| **HandDistP4_R** | 0.33 ± 0.12 | 0.28 ± 0.10 | 0.24 ± 0.09 |
| **HandDistP5_R** | 0.15 ± 0.12 | 0.04 ± 0.05 | 0.04 ± 0.05 |
| **Clavicula_L** | 1.17 ± 0.42 | 0.96 ± 0.33 | 0.80 ± 0.28 |
| **Scapula_L** | 1.70 ± 0.52 | 1.39 ± 0.39 | 1.24 ± 0.34 |
| **Humerus_L** | 0.88 ± 0.28 | 0.77 ± 0.24 | 0.67 ± 0.21 |
| **Radius_L** | 0.67 ± 0.15 | 0.54 ± 0.12 | 0.48 ± 0.12 |
| **Ulna_L** | 0.80 ± 0.20 | 0.65 ± 0.16 | 0.55 ± 0.14 |
| **HandLuna_L** | 0.37 ± 0.11 | 0.31 ± 0.11 | 0.27 ± 0.11 |
| **HandScaphoid_L** | 0.38 ± 0.13 | 0.32 ± 0.12 | 0.28 ± 0.11 |
| **HandTriquetrum_L** | 0.30 ± 0.12 | 0.26 ± 0.11 | 0.23 ± 0.11 |
| **HandPisiform_L** | 0.30 ± 0.06 | 0.27 ± 0.05 | 0.24 ± 0.05 |
| **HandHamata_L** | 0.37 ± 0.10 | 0.31 ± 0.10 | 0.28 ± 0.10 |
| **HandCapitatum_L** | 0.37 ± 0.11 | 0.32 ± 0.11 | 0.29 ± 0.11 |
| **HandTrapezoideum_L** | 0.32 ± 0.11 | 0.27 ± 0.10 | 0.24 ± 0.09 |
| **HandTrapezium_L** | 0.31 ± 0.11 | 0.26 ± 0.11 | 0.24 ± 0.11 |
| **HandMeta1_L** | 0.53 ± 0.11 | 0.44 ± 0.10 | 0.38 ± 0.09 |
| **HandMeta2_L** | 0.66 ± 0.16 | 0.53 ± 0.14 | 0.44 ± 0.11 |
| **HandMeta3_L** | 0.77 ± 0.22 | 0.60 ± 0.16 | 0.50 ± 0.14 |
| **HandMeta4_L** | 0.64 ± 0.13 | 0.53 ± 0.11 | 0.43 ± 0.09 |
| **HandMeta5_L** | 0.66 ± 0.16 | 0.54 ± 0.11 | 0.43 ± 0.09 |
| **HandProxP1_L** | 0.43 ± 0.08 | 0.36 ± 0.07 | 0.30 ± 0.06 |
| **HandProxP2_L** | 0.52 ± 0.11 | 0.43 ± 0.09 | 0.37 ± 0.08 |
| **HandProxP3_L** | 0.55 ± 0.11 | 0.46 ± 0.10 | 0.38 ± 0.08 |
| **HandProxP4_L** | 0.62 ± 0.16 | 0.50 ± 0.14 | 0.44 ± 0.12 |
| **HandProxP5_L** | 0.54 ± 0.14 | 0.46 ± 0.11 | 0.37 ± 0.09 |
| **HandMidP2_L** | 0.32 ± 0.10 | 0.28 ± 0.09 | 0.23 ± 0.08 |
| **HandMidP3_L** | 0.36 ± 0.12 | 0.31 ± 0.10 | 0.26 ± 0.09 |
| **HandMidP4_L** | 0.37 ± 0.12 | 0.30 ± 0.10 | 0.26 ± 0.09 |
| **HandMidP5_L** | 0.30 ± 0.10 | 0.25 ± 0.09 | 0.21 ± 0.08 |
| **HandDistP1_L** | 0.34 ± 0.10 | 0.26 ± 0.09 | 0.21 ± 0.09 |
| **HandDistP2_L** | 0.12 ± 0.11 | 0.02 ± 0.02 | 0.02 ± 0.02 |
| **HandDistP3_L** | 0.32 ± 0.10 | 0.26 ± 0.08 | 0.22 ± 0.07 |
| **HandDistP4_L** | 0.33 ± 0.13 | 0.29 ± 0.12 | 0.24 ± 0.10 |
| **HandDistP5_L** | 0.14 ± 0.09 | 0.03 ± 0.02 | 0.03 ± 0.02 |
| **Rib1_R** | 1.06 ± 0.41 | 0.83 ± 0.33 | 0.68 ± 0.28 |
| **Rib2_R** | 1.21 ± 0.37 | 0.98 ± 0.28 | 0.76 ± 0.21 |
| **Rib3_R** | 1.20 ± 0.31 | 0.98 ± 0.26 | 0.82 ± 0.24 |
| **Rib4_R** | 1.25 ± 0.38 | 1.00 ± 0.29 | 0.82 ± 0.23 |
| **Rib5_R** | 1.25 ± 0.31 | 1.02 ± 0.26 | 0.82 ± 0.22 |
| **Rib6_R** | 1.36 ± 0.40 | 1.06 ± 0.32 | 0.84 ± 0.29 |
| **Rib7_R** | 1.37 ± 0.44 | 1.09 ± 0.36 | 0.90 ± 0.33 |
| **Rib8_R** | 1.38 ± 0.44 | 1.04 ± 0.30 | 0.84 ± 0.25 |
| **Rib9_R** | 1.23 ± 0.36 | 0.98 ± 0.26 | 0.79 ± 0.22 |
| **Rib10_R** | 1.13 ± 0.42 | 0.90 ± 0.36 | 0.70 ± 0.26 |
| **Rib11_R** | 1.02 ± 0.31 | 0.82 ± 0.28 | 0.68 ± 0.26 |
| **Rib12_R** | 1.08 ± 0.33 | 0.84 ± 0.26 | 0.70 ± 0.21 |
| **Rib1_L** | 1.11 ± 0.34 | 0.92 ± 0.30 | 0.74 ± 0.27 |
| **Rib2_L** | 1.20 ± 0.34 | 0.96 ± 0.26 | 0.76 ± 0.22 |
| **Rib3_L** | 1.24 ± 0.31 | 1.04 ± 0.26 | 0.80 ± 0.20 |
| **Rib4_L** | 1.34 ± 0.41 | 1.06 ± 0.32 | 0.86 ± 0.27 |
| **Rib5_L** | 1.29 ± 0.36 | 1.08 ± 0.35 | 0.87 ± 0.27 |
| **Rib6_L** | 1.37 ± 0.37 | 1.05 ± 0.28 | 0.86 ± 0.24 |
| **Rib7_L** | 1.38 ± 0.45 | 1.11 ± 0.35 | 0.92 ± 0.31 |
| **Rib8_L** | 1.31 ± 0.32 | 1.05 ± 0.25 | 0.85 ± 0.22 |
| **Rib9_L** | 1.21 ± 0.28 | 0.99 ± 0.23 | 0.81 ± 0.20 |
| **Rib10_L** | 1.13 ± 0.42 | 0.90 ± 0.36 | 0.73 ± 0.31 |
| **Rib11_L** | 1.01 ± 0.27 | 0.80 ± 0.24 | 0.65 ± 0.20 |
| **Rib12_L** | 1.08 ± 0.30 | 0.87 ± 0.23 | 0.73 ± 0.22 |
| **Sternum** | 1.65 ± 0.50 | 1.31 ± 0.38 | 1.04 ± 0.28 |
| **T1** | 0.95 ± 0.19 | 0.81 ± 0.16 | 0.71 ± 0.14 |
| **T2** | 0.94 ± 0.20 | 0.81 ± 0.18 | 0.72 ± 0.17 |
| **T3** | 0.88 ± 0.14 | 0.76 ± 0.13 | 0.67 ± 0.12 |
| **T4** | 0.88 ± 0.14 | 0.76 ± 0.13 | 0.67 ± 0.12 |
| **T5** | 0.89 ± 0.17 | 0.76 ± 0.14 | 0.67 ± 0.14 |
| **T6** | 0.86 ± 0.15 | 0.76 ± 0.13 | 0.67 ± 0.12 |
| **T7** | 0.85 ± 0.16 | 0.74 ± 0.15 | 0.66 ± 0.13 |
| **T8** | 0.84 ± 0.14 | 0.73 ± 0.12 | 0.66 ± 0.12 |
| **T9** | 0.86 ± 0.14 | 0.75 ± 0.13 | 0.67 ± 0.12 |
| **T10** | 0.93 ± 0.15 | 0.81 ± 0.14 | 0.72 ± 0.13 |
| **T11** | 0.99 ± 0.16 | 0.86 ± 0.15 | 0.77 ± 0.13 |
| **T12** | 1.09 ± 0.24 | 0.94 ± 0.23 | 0.83 ± 0.21 |
| **L1** | 1.03 ± 0.20 | 0.91 ± 0.18 | 0.81 ± 0.17 |
| **L2** | 1.05 ± 0.21 | 0.91 ± 0.18 | 0.82 ± 0.16 |
| **L3** | 1.08 ± 0.19 | 0.94 ± 0.17 | 0.86 ± 0.16 |
| **L4** | 1.17 ± 0.22 | 1.02 ± 0.19 | 0.91 ± 0.17 |
| **L5** | 1.31 ± 0.36 | 1.16 ± 0.34 | 1.05 ± 0.33 |
| **Sacrum** | 1.95 ± 0.37 | 1.68 ± 0.32 | 1.51 ± 0.30 |
| **Pelvis_R** | 2.03 ± 0.41 | 1.83 ± 0.37 | 1.68 ± 0.34 |
| **Femur_R** | 1.70 ± 0.42 | 1.39 ± 0.33 | 1.12 ± 0.27 |
| **Patella_R** | 0.51 ± 0.13 | 0.45 ± 0.12 | 0.39 ± 0.11 |
| **Tibia_R** | 1.01 ± 0.32 | 0.85 ± 0.28 | 0.75 ± 0.27 |
| **Fibula_R** | 0.85 ± 0.30 | 0.71 ± 0.26 | 0.63 ± 0.24 |
| **Tal_R** | 0.80 ± 0.35 | 0.67 ± 0.30 | 0.59 ± 0.25 |
| **Cal_R** | 0.98 ± 0.21 | 0.85 ± 0.19 | 0.74 ± 0.18 |
| **Nav_R** | 0.50 ± 0.16 | 0.39 ± 0.12 | 0.32 ± 0.10 |
| **MedCun_R** | 0.43 ± 0.10 | 0.38 ± 0.10 | 0.33 ± 0.08 |
| **InterCun_R** | 0.41 ± 0.09 | 0.34 ± 0.07 | 0.29 ± 0.06 |
| **LatCun_R** | 0.37 ± 0.08 | 0.31 ± 0.07 | 0.27 ± 0.06 |
| **Cub_R** | 0.51 ± 0.13 | 0.42 ± 0.11 | 0.32 ± 0.10 |
| **FootMeta1_R** | 0.48 ± 0.13 | 0.39 ± 0.11 | 0.30 ± 0.09 |
| **FootMeta2_R** | 0.54 ± 0.13 | 0.42 ± 0.10 | 0.34 ± 0.08 |
| **FootMeta3_R** | 0.49 ± 0.12 | 0.37 ± 0.09 | 0.30 ± 0.08 |
| **FootMeta4_R** | 0.53 ± 0.17 | 0.40 ± 0.11 | 0.30 ± 0.08 |
| **FootMeta5_R** | 0.52 ± 0.17 | 0.40 ± 0.10 | 0.32 ± 0.08 |
| **FootProxP1_R** | 0.40 ± 0.16 | 0.31 ± 0.12 | 0.24 ± 0.11 |
| **FootProxP2_R** | 0.34 ± 0.12 | 0.25 ± 0.10 | 0.20 ± 0.09 |
| **FootProxP3_R** | 0.34 ± 0.11 | 0.26 ± 0.10 | 0.19 ± 0.09 |
| **FootProxP4_R** | 0.31 ± 0.10 | 0.23 ± 0.09 | 0.18 ± 0.08 |
| **FootProxP5_R** | 0.29 ± 0.10 | 0.21 ± 0.08 | 0.17 ± 0.07 |
| **FootMidP2_R** | 0.17 ± 0.11 | 0.06 ± 0.06 | 0.06 ± 0.06 |
| **FootMidP3_R** | 0.20 ± 0.12 | 0.08 ± 0.09 | 0.06 ± 0.09 |
| **FootMidP4_R** | 0.07 ± 0.08 | 0.07 ± 0.08 | 0.04 ± 0.04 |
| **FootMidP5_R** | 0.07 ± 0.05 | 0.07 ± 0.05 | 0.02 ± 0.02 |
| **FootDistP1_R** | 0.33 ± 0.13 | 0.25 ± 0.11 | 0.19 ± 0.10 |
| **FootDistP2_R** | 0.12 ± 0.13 | 0.10 ± 0.12 | 0.08 ± 0.10 |
| **FootDistP3_R** | 0.13 ± 0.11 | 0.10 ± 0.10 | 0.06 ± 0.08 |
| **FootDistP4_R** | 0.12 ± 0.09 | 0.09 ± 0.08 | 0.05 ± 0.07 |
| **FootDistP5_R** | 0.14 ± 0.12 | 0.10 ± 0.09 | 0.08 ± 0.08 |
| **FootSesaMed_R** | 0.18 ± 0.13 | 0.14 ± 0.12 | 0.13 ± 0.11 |
| **FootSesaLat_R** | 0.16 ± 0.11 | 0.13 ± 0.10 | 0.11 ± 0.09 |
| **Pelvis_L** | 2.02 ± 0.45 | 1.81 ± 0.40 | 1.68 ± 0.38 |
| **Femur_L** | 1.91 ± 0.75 | 1.50 ± 0.54 | 1.25 ± 0.51 |
| **Patella_L** | 0.51 ± 0.11 | 0.44 ± 0.10 | 0.38 ± 0.09 |
| **Tibia_L** | 1.01 ± 0.41 | 0.86 ± 0.37 | 0.77 ± 0.34 |
| **Fibula_L** | 0.76 ± 0.18 | 0.64 ± 0.14 | 0.56 ± 0.13 |
| **Tal_L** | 0.76 ± 0.18 | 0.66 ± 0.17 | 0.56 ± 0.14 |
| **Cal_L** | 1.03 ± 0.23 | 0.88 ± 0.20 | 0.77 ± 0.19 |
| **Nav_L** | 0.48 ± 0.14 | 0.39 ± 0.12 | 0.32 ± 0.11 |
| **MedCun_L** | 0.43 ± 0.09 | 0.37 ± 0.08 | 0.33 ± 0.07 |
| **InterCun_L** | 0.43 ± 0.12 | 0.36 ± 0.09 | 0.29 ± 0.07 |
| **LatCun_L** | 0.38 ± 0.07 | 0.31 ± 0.06 | 0.27 ± 0.05 |
| **Cub_L** | 0.53 ± 0.14 | 0.44 ± 0.13 | 0.34 ± 0.10 |
| **FootMeta1_L** | 0.51 ± 0.13 | 0.40 ± 0.10 | 0.31 ± 0.09 |
| **FootMeta2_L** | 0.53 ± 0.13 | 0.43 ± 0.12 | 0.32 ± 0.08 |
| **FootMeta3_L** | 0.48 ± 0.14 | 0.38 ± 0.12 | 0.29 ± 0.09 |
| **FootMeta4_L** | 0.50 ± 0.13 | 0.41 ± 0.10 | 0.31 ± 0.08 |
| **FootMeta5_L** | 0.51 ± 0.19 | 0.41 ± 0.15 | 0.33 ± 0.13 |
| **FootProxP1_L** | 0.41 ± 0.17 | 0.33 ± 0.15 | 0.26 ± 0.14 |
| **FootProxP2_L** | 0.37 ± 0.12 | 0.28 ± 0.10 | 0.22 ± 0.10 |
| **FootProxP3_L** | 0.35 ± 0.12 | 0.27 ± 0.10 | 0.20 ± 0.09 |
| **FootProxP4_L** | 0.33 ± 0.12 | 0.26 ± 0.10 | 0.20 ± 0.09 |
| **FootProxP5_L** | 0.30 ± 0.11 | 0.23 ± 0.09 | 0.17 ± 0.08 |
| **FootMidP2_L** | 0.16 ± 0.11 | 0.08 ± 0.09 | 0.08 ± 0.09 |
| **FootMidP3_L** | 0.20 ± 0.14 | 0.09 ± 0.09 | 0.02 ± 0.04 |
| **FootMidP4_L** | 0.08 ± 0.07 | 0.08 ± 0.07 | 0.04 ± 0.05 |
| **FootMidP5_L** | 0.06 ± 0.05 | 0.06 ± 0.05 | 0.03 ± 0.03 |
| **FootDistP1_L** | 0.31 ± 0.13 | 0.25 ± 0.10 | 0.18 ± 0.08 |
| **FootDistP2_L** | 0.15 ± 0.13 | 0.10 ± 0.11 | 0.07 ± 0.10 |
| **FootDistP3_L** | 0.15 ± 0.11 | 0.06 ± 0.08 | 0.06 ± 0.07 |
| **FootDistP4_L** | 0.14 ± 0.11 | 0.11 ± 0.09 | 0.07 ± 0.08 |
| **FootDistP5_L** | 0.16 ± 0.11 | 0.11 ± 0.10 | 0.08 ± 0.07 |
| **FootSesaMed_L** | 0.29 ± 0.47 | 0.23 ± 0.48 | 0.19 ± 0.48 |
| **FootSesaLat_L** | 0.16 ± 0.11 | 0.13 ± 0.10 | 0.11 ± 0.10 |

### C.2 Male SSMs

|  | **80% variance [mm]** | **90% variance [mm]** | **95% variance [mm]** |
|---|---|---|---|
| **Full body skeleton** | 17.93 ± 3.88 | 15.27 ± 4.14 | 13.12 ± 2.23 |
| **Head** | 2.36 ± 0.57 | 2.14 ± 0.46 | 2.00 ± 0.44 |
| **Jaw** | 1.84 ± 0.38 | 1.61 ± 0.39 | 1.42 ± 0.34 |
| **C1** | 1.11 ± 0.20 | 1.01 ± 0.18 | 0.95 ± 0.17 |
| **C2** | 1.10 ± 0.25 | 1.01 ± 0.24 | 0.94 ± 0.21 |
| **C3** | 1.02 ± 0.24 | 0.96 ± 0.23 | 0.89 ± 0.22 |
| **C4** | 0.98 ± 0.22 | 0.91 ± 0.20 | 0.84 ± 0.18 |
| **C5** | 1.05 ± 0.25 | 0.95 ± 0.24 | 0.89 ± 0.22 |
| **C6** | 1.09 ± 0.21 | 0.99 ± 0.20 | 0.94 ± 0.20 |
| **C7** | 1.08 ± 0.24 | 1.00 ± 0.23 | 0.94 ± 0.21 |
| **Clavicula_R** | 1.32 ± 0.33 | 1.19 ± 0.31 | 1.06 ± 0.26 |
| **Scapula_R** | 2.03 ± 0.46 | 1.81 ± 0.37 | 1.68 ± 0.34 |
| **Humerus_R** | 1.11 ± 0.32 | 0.98 ± 0.30 | 0.91 ± 0.31 |
| **Radius_R** | 0.85 ± 0.31 | 0.73 ± 0.25 | 0.67 ± 0.23 |
| **Ulna_R** | 0.93 ± 0.20 | 0.79 ± 0.16 | 0.73 ± 0.14 |
| **HandLuna_R** | 0.47 ± 0.13 | 0.40 ± 0.12 | 0.36 ± 0.12 |
| **HandScaphoid_R** | 0.48 ± 0.17 | 0.43 ± 0.18 | 0.38 ± 0.17 |
| **HandTriquetrum_R** | 0.35 ± 0.11 | 0.30 ± 0.11 | 0.26 ± 0.10 |
| **HandPisiform_R** | 0.35 ± 0.08 | 0.32 ± 0.08 | 0.29 ± 0.07 |
| **HandHamata_R** | 0.46 ± 0.11 | 0.41 ± 0.11 | 0.39 ± 0.10 |
| **HandCapitatum_R** | 0.51 ± 0.17 | 0.45 ± 0.16 | 0.42 ± 0.16 |
| **HandTrapezoideum_R** | 0.38 ± 0.13 | 0.34 ± 0.11 | 0.32 ± 0.11 |
| **HandTrapezium_R** | 0.46 ± 0.18 | 0.40 ± 0.16 | 0.37 ± 0.16 |
| **HandMeta1_R** | 0.62 ± 0.12 | 0.56 ± 0.11 | 0.51 ± 0.11 |
| **HandMeta2_R** | 0.81 ± 0.21 | 0.72 ± 0.19 | 0.63 ± 0.16 |
| **HandMeta3_R** | 0.86 ± 0.20 | 0.76 ± 0.18 | 0.66 ± 0.16 |
| **HandMeta4_R** | 0.78 ± 0.17 | 0.70 ± 0.17 | 0.59 ± 0.13 |
| **HandMeta5_R** | 0.84 ± 0.23 | 0.72 ± 0.18 | 0.65 ± 0.17 |
| **HandProxP1_R** | 0.50 ± 0.11 | 0.45 ± 0.10 | 0.41 ± 0.09 |
| **HandProxP2_R** | 0.59 ± 0.18 | 0.53 ± 0.15 | 0.48 ± 0.15 |
| **HandProxP3_R** | 0.67 ± 0.17 | 0.57 ± 0.16 | 0.52 ± 0.15 |
| **HandProxP4_R** | 0.67 ± 0.21 | 0.59 ± 0.18 | 0.53 ± 0.16 |
| **HandProxP5_R** | 0.65 ± 0.17 | 0.58 ± 0.16 | 0.51 ± 0.13 |
| **HandMidP2_R** | 0.36 ± 0.10 | 0.33 ± 0.10 | 0.30 ± 0.09 |
| **HandMidP3_R** | 0.41 ± 0.12 | 0.37 ± 0.12 | 0.35 ± 0.11 |
| **HandMidP4_R** | 0.42 ± 0.11 | 0.37 ± 0.11 | 0.34 ± 0.10 |
| **HandMidP5_R** | 0.38 ± 0.08 | 0.35 ± 0.08 | 0.31 ± 0.08 |
| **HandDistP1_R** | 0.37 ± 0.09 | 0.29 ± 0.08 | 0.25 ± 0.08 |
| **HandDistP2_R** | 0.11 ± 0.09 | 0.02 ± 0.02 | 0.02 ± 0.02 |
| **HandDistP3_R** | 0.36 ± 0.12 | 0.32 ± 0.11 | 0.30 ± 0.11 |
| **HandDistP4_R** | 0.38 ± 0.11 | 0.34 ± 0.09 | 0.30 ± 0.09 |
| **HandDistP5_R** | 0.12 ± 0.17 | 0.02 ± 0.02 | 0.02 ± 0.02 |
| **Clavicula_L** | 1.45 ± 0.53 | 1.27 ± 0.50 | 1.12 ± 0.41 |
| **Scapula_L** | 2.21 ± 0.70 | 1.91 ± 0.60 | 1.76 ± 0.53 |
| **Humerus_L** | 1.07 ± 0.34 | 0.99 ± 0.32 | 0.90 ± 0.30 |
| **Radius_L** | 0.83 ± 0.18 | 0.72 ± 0.16 | 0.64 ± 0.14 |
| **Ulna_L** | 0.95 ± 0.23 | 0.84 ± 0.22 | 0.77 ± 0.21 |
| **HandLuna_L** | 0.44 ± 0.13 | 0.38 ± 0.12 | 0.34 ± 0.12 |
| **HandScaphoid_L** | 0.48 ± 0.16 | 0.42 ± 0.14 | 0.39 ± 0.14 |
| **HandTriquetrum_L** | 0.35 ± 0.12 | 0.31 ± 0.11 | 0.30 ± 0.11 |
| **HandPisiform_L** | 0.37 ± 0.06 | 0.33 ± 0.06 | 0.31 ± 0.05 |
| **HandHamata_L** | 0.43 ± 0.11 | 0.40 ± 0.10 | 0.38 ± 0.10 |
| **HandCapitatum_L** | 0.45 ± 0.13 | 0.41 ± 0.13 | 0.38 ± 0.12 |
| **HandTrapezoideum_L** | 0.38 ± 0.12 | 0.33 ± 0.10 | 0.31 ± 0.10 |
| **HandTrapezium_L** | 0.37 ± 0.11 | 0.35 ± 0.11 | 0.32 ± 0.12 |
| **HandMeta1_L** | 0.63 ± 0.16 | 0.56 ± 0.13 | 0.50 ± 0.11 |
| **HandMeta2_L** | 0.78 ± 0.18 | 0.71 ± 0.16 | 0.59 ± 0.14 |
| **HandMeta3_L** | 0.93 ± 0.25 | 0.77 ± 0.20 | 0.66 ± 0.18 |
| **HandMeta4_L** | 0.75 ± 0.18 | 0.64 ± 0.17 | 0.57 ± 0.14 |
| **HandMeta5_L** | 0.77 ± 0.19 | 0.66 ± 0.16 | 0.57 ± 0.12 |
| **HandProxP1_L** | 0.48 ± 0.10 | 0.44 ± 0.09 | 0.41 ± 0.08 |
| **HandProxP2_L** | 0.58 ± 0.12 | 0.51 ± 0.10 | 0.48 ± 0.10 |
| **HandProxP3_L** | 0.62 ± 0.14 | 0.54 ± 0.12 | 0.48 ± 0.11 |
| **HandProxP4_L** | 0.71 ± 0.22 | 0.63 ± 0.21 | 0.56 ± 0.18 |
| **HandProxP5_L** | 0.59 ± 0.17 | 0.53 ± 0.14 | 0.48 ± 0.13 |
| **HandMidP2_L** | 0.37 ± 0.09 | 0.32 ± 0.08 | 0.30 ± 0.08 |
| **HandMidP3_L** | 0.42 ± 0.12 | 0.39 ± 0.11 | 0.37 ± 0.11 |
| **HandMidP4_L** | 0.43 ± 0.11 | 0.38 ± 0.10 | 0.35 ± 0.10 |
| **HandMidP5_L** | 0.35 ± 0.12 | 0.32 ± 0.11 | 0.30 ± 0.11 |
| **HandDistP1_L** | 0.41 ± 0.13 | 0.33 ± 0.12 | 0.28 ± 0.10 |
| **HandDistP2_L** | 0.10 ± 0.09 | 0.10 ± 0.09 | 0.02 ± 0.03 |
| **HandDistP3_L** | 0.39 ± 0.08 | 0.33 ± 0.07 | 0.30 ± 0.07 |
| **HandDistP4_L** | 0.39 ± 0.12 | 0.34 ± 0.10 | 0.31 ± 0.10 |
| **HandDistP5_L** | 0.15 ± 0.12 | 0.02 ± 0.01 | 0.02 ± 0.01 |
| **Rib1_R** | 1.29 ± 0.46 | 1.06 ± 0.37 | 0.93 ± 0.32 |
| **Rib2_R** | 1.44 ± 0.35 | 1.23 ± 0.32 | 1.06 ± 0.29 |
| **Rib3_R** | 1.46 ± 0.39 | 1.22 ± 0.36 | 1.04 ± 0.31 |
| **Rib4_R** | 1.48 ± 0.43 | 1.24 ± 0.38 | 1.08 ± 0.31 |
| **Rib5_R** | 1.48 ± 0.36 | 1.19 ± 0.30 | 1.05 ± 0.27 |
| **Rib6_R** | 1.42 ± 0.36 | 1.18 ± 0.33 | 1.01 ± 0.26 |
| **Rib7_R** | 1.47 ± 0.42 | 1.24 ± 0.38 | 1.05 ± 0.34 |
| **Rib8_R** | 1.53 ± 0.51 | 1.30 ± 0.46 | 1.09 ± 0.40 |
| **Rib9_R** | 1.36 ± 0.39 | 1.12 ± 0.26 | 0.98 ± 0.23 |
| **Rib10_R** | 1.32 ± 0.54 | 1.12 ± 0.45 | 0.92 ± 0.39 |
| **Rib11_R** | 1.18 ± 0.42 | 1.00 ± 0.36 | 0.88 ± 0.32 |
| **Rib12_R** | 1.21 ± 0.34 | 1.01 ± 0.26 | 0.88 ± 0.23 |
| **Rib1_L** | 1.37 ± 0.40 | 1.16 ± 0.37 | 0.96 ± 0.29 |
| **Rib2_L** | 1.48 ± 0.42 | 1.26 ± 0.39 | 1.06 ± 0.33 |
| **Rib3_L** | 1.50 ± 0.32 | 1.27 ± 0.29 | 1.12 ± 0.27 |
| **Rib4_L** | 1.58 ± 0.48 | 1.27 ± 0.37 | 1.13 ± 0.36 |
| **Rib5_L** | 1.45 ± 0.42 | 1.27 ± 0.40 | 1.05 ± 0.32 |
| **Rib6_L** | 1.45 ± 0.35 | 1.20 ± 0.30 | 1.04 ± 0.25 |
| **Rib7_L** | 1.51 ± 0.43 | 1.31 ± 0.41 | 1.09 ± 0.34 |
| **Rib8_L** | 1.46 ± 0.34 | 1.22 ± 0.26 | 1.02 ± 0.24 |
| **Rib9_L** | 1.35 ± 0.29 | 1.16 ± 0.25 | 1.00 ± 0.21 |
| **Rib10_L** | 1.35 ± 0.56 | 1.16 ± 0.54 | 0.98 ± 0.51 |
| **Rib11_L** | 1.08 ± 0.32 | 0.93 ± 0.28 | 0.81 ± 0.24 |
| **Rib12_L** | 1.24 ± 0.37 | 1.05 ± 0.32 | 0.89 ± 0.23 |
| **Sternum** | 2.03 ± 0.55 | 1.67 ± 0.43 | 1.47 ± 0.39 |
| **T1** | 1.13 ± 0.19 | 1.02 ± 0.17 | 0.94 ± 0.16 |
| **T2** | 1.12 ± 0.24 | 1.02 ± 0.22 | 0.95 ± 0.21 |
| **T3** | 1.03 ± 0.17 | 0.93 ± 0.16 | 0.88 ± 0.15 |
| **T4** | 1.05 ± 0.18 | 0.94 ± 0.15 | 0.89 ± 0.14 |
| **T5** | 1.07 ± 0.18 | 0.98 ± 0.16 | 0.91 ± 0.17 |
| **T6** | 1.02 ± 0.18 | 0.94 ± 0.17 | 0.89 ± 0.16 |
| **T7** | 1.02 ± 0.19 | 0.92 ± 0.18 | 0.88 ± 0.17 |
| **T8** | 1.00 ± 0.17 | 0.92 ± 0.15 | 0.85 ± 0.13 |
| **T9** | 1.03 ± 0.16 | 0.95 ± 0.16 | 0.91 ± 0.15 |
| **T10** | 1.06 ± 0.16 | 0.99 ± 0.16 | 0.92 ± 0.15 |
| **T11** | 1.19 ± 0.19 | 1.10 ± 0.17 | 1.03 ± 0.16 |
| **T12** | 1.32 ± 0.27 | 1.22 ± 0.26 | 1.15 ± 0.26 |
| **L1** | 1.26 ± 0.26 | 1.14 ± 0.24 | 1.08 ± 0.23 |
| **L2** | 1.28 ± 0.25 | 1.18 ± 0.23 | 1.13 ± 0.23 |
| **L3** | 1.30 ± 0.25 | 1.21 ± 0.24 | 1.13 ± 0.22 |
| **L4** | 1.37 ± 0.26 | 1.26 ± 0.23 | 1.19 ± 0.22 |
| **L5** | 1.46 ± 0.29 | 1.35 ± 0.27 | 1.28 ± 0.26 |
| **Sacrum** | 2.14 ± 0.38 | 1.94 ± 0.34 | 1.83 ± 0.34 |
| **Pelvis_R** | 2.25 ± 0.43 | 2.12 ± 0.42 | 2.05 ± 0.40 |
| **Femur_R** | 2.03 ± 0.56 | 1.63 ± 0.35 | 1.45 ± 0.30 |
| **Patella_R** | 0.60 ± 0.12 | 0.55 ± 0.12 | 0.52 ± 0.11 |
| **Tibia_R** | 1.18 ± 0.41 | 1.08 ± 0.41 | 1.00 ± 0.40 |
| **Fibula_R** | 1.05 ± 0.34 | 0.96 ± 0.33 | 0.85 ± 0.31 |
| **Tal_R** | 1.03 ± 0.53 | 0.94 ± 0.49 | 0.86 ± 0.44 |
| **Cal_R** | 1.25 ± 0.26 | 1.14 ± 0.23 | 1.08 ± 0.23 |
| **Nav_R** | 0.61 ± 0.20 | 0.51 ± 0.16 | 0.45 ± 0.14 |
| **MedCun_R** | 0.54 ± 0.16 | 0.49 ± 0.14 | 0.46 ± 0.13 |
| **InterCun_R** | 0.48 ± 0.11 | 0.42 ± 0.10 | 0.38 ± 0.09 |
| **LatCun_R** | 0.45 ± 0.15 | 0.41 ± 0.13 | 0.38 ± 0.12 |
| **Cub_R** | 0.64 ± 0.14 | 0.58 ± 0.14 | 0.51 ± 0.13 |
| **FootMeta1_R** | 0.61 ± 0.18 | 0.52 ± 0.14 | 0.43 ± 0.11 |
| **FootMeta2_R** | 0.65 ± 0.14 | 0.55 ± 0.13 | 0.47 ± 0.12 |
| **FootMeta3_R** | 0.60 ± 0.14 | 0.48 ± 0.13 | 0.40 ± 0.11 |
| **FootMeta4_R** | 0.64 ± 0.18 | 0.54 ± 0.15 | 0.45 ± 0.13 |
| **FootMeta5_R** | 0.62 ± 0.17 | 0.50 ± 0.12 | 0.45 ± 0.12 |
| **FootProxP1_R** | 0.46 ± 0.18 | 0.38 ± 0.16 | 0.32 ± 0.15 |
| **FootProxP2_R** | 0.41 ± 0.13 | 0.33 ± 0.11 | 0.27 ± 0.10 |
| **FootProxP3_R** | 0.39 ± 0.12 | 0.33 ± 0.11 | 0.25 ± 0.09 |
| **FootProxP4_R** | 0.38 ± 0.11 | 0.30 ± 0.08 | 0.24 ± 0.07 |
| **FootProxP5_R** | 0.36 ± 0.11 | 0.28 ± 0.08 | 0.23 ± 0.07 |
| **FootMidP2_R** | 0.16 ± 0.10 | 0.05 ± 0.05 | 0.05 ± 0.05 |
| **FootMidP3_R** | 0.21 ± 0.12 | 0.09 ± 0.10 | 0.05 ± 0.05 |
| **FootMidP4_R** | 0.09 ± 0.09 | 0.09 ± 0.09 | 0.05 ± 0.04 |
| **FootMidP5_R** | 0.08 ± 0.05 | 0.08 ± 0.05 | 0.03 ± 0.03 |
| **FootDistP1_R** | 0.39 ± 0.14 | 0.32 ± 0.12 | 0.26 ± 0.11 |
| **FootDistP2_R** | 0.20 ± 0.13 | 0.14 ± 0.13 | 0.12 ± 0.13 |
| **FootDistP3_R** | 0.16 ± 0.12 | 0.11 ± 0.09 | 0.08 ± 0.08 |
| **FootDistP4_R** | 0.15 ± 0.10 | 0.11 ± 0.10 | 0.08 ± 0.10 |
| **FootDistP5_R** | 0.15 ± 0.12 | 0.10 ± 0.11 | 0.07 ± 0.10 |
| **FootSesaMed_R** | 0.23 ± 0.16 | 0.20 ± 0.15 | 0.18 ± 0.14 |
| **FootSesaLat_R** | 0.20 ± 0.12 | 0.17 ± 0.12 | 0.15 ± 0.11 |
| **Pelvis_L** | 2.25 ± 0.55 | 2.13 ± 0.54 | 2.08 ± 0.53 |
| **Femur_L** | 2.20 ± 0.84 | 1.83 ± 0.76 | 1.57 ± 0.72 |
| **Patella_L** | 0.62 ± 0.14 | 0.57 ± 0.13 | 0.53 ± 0.12 |
| **Tibia_L** | 1.26 ± 0.49 | 1.12 ± 0.47 | 1.04 ± 0.45 |
| **Fibula_L** | 0.90 ± 0.20 | 0.82 ± 0.19 | 0.73 ± 0.17 |
| **Tal_L** | 0.95 ± 0.25 | 0.88 ± 0.23 | 0.83 ± 0.22 |
| **Cal_L** | 1.28 ± 0.26 | 1.18 ± 0.24 | 1.11 ± 0.23 |
| **Nav_L** | 0.62 ± 0.17 | 0.52 ± 0.14 | 0.46 ± 0.14 |
| **MedCun_L** | 0.52 ± 0.11 | 0.48 ± 0.11 | 0.44 ± 0.10 |
| **InterCun_L** | 0.47 ± 0.09 | 0.42 ± 0.08 | 0.38 ± 0.07 |
| **LatCun_L** | 0.43 ± 0.10 | 0.39 ± 0.09 | 0.36 ± 0.08 |
| **Cub_L** | 0.68 ± 0.17 | 0.60 ± 0.16 | 0.52 ± 0.13 |
| **FootMeta1_L** | 0.60 ± 0.12 | 0.50 ± 0.11 | 0.42 ± 0.10 |
| **FootMeta2_L** | 0.63 ± 0.16 | 0.54 ± 0.14 | 0.47 ± 0.13 |
| **FootMeta3_L** | 0.60 ± 0.18 | 0.49 ± 0.14 | 0.42 ± 0.13 |
| **FootMeta4_L** | 0.63 ± 0.20 | 0.52 ± 0.16 | 0.44 ± 0.13 |
| **FootMeta5_L** | 0.67 ± 0.24 | 0.53 ± 0.18 | 0.46 ± 0.17 |
| **FootProxP1_L** | 0.47 ± 0.20 | 0.38 ± 0.16 | 0.33 ± 0.14 |
| **FootProxP2_L** | 0.43 ± 0.14 | 0.34 ± 0.10 | 0.29 ± 0.09 |
| **FootProxP3_L** | 0.42 ± 0.13 | 0.33 ± 0.09 | 0.26 ± 0.09 |
| **FootProxP4_L** | 0.40 ± 0.14 | 0.32 ± 0.11 | 0.26 ± 0.09 |
| **FootProxP5_L** | 0.37 ± 0.11 | 0.28 ± 0.09 | 0.24 ± 0.08 |
| **FootMidP2_L** | 0.19 ± 0.11 | 0.11 ± 0.09 | 0.05 ± 0.07 |
| **FootMidP3_L** | 0.21 ± 0.15 | 0.08 ± 0.08 | 0.08 ± 0.08 |
| **FootMidP4_L** | 0.09 ± 0.07 | 0.09 ± 0.07 | 0.04 ± 0.04 |
| **FootMidP5_L** | 0.07 ± 0.06 | 0.07 ± 0.06 | 0.03 ± 0.03 |
| **FootDistP1_L** | 0.38 ± 0.11 | 0.31 ± 0.10 | 0.25 ± 0.09 |
| **FootDistP2_L** | 0.17 ± 0.14 | 0.14 ± 0.13 | 0.10 ± 0.13 |
| **FootDistP3_L** | 0.16 ± 0.11 | 0.10 ± 0.10 | 0.06 ± 0.07 |
| **FootDistP4_L** | 0.16 ± 0.10 | 0.12 ± 0.08 | 0.08 ± 0.07 |
| **FootDistP5_L** | 0.19 ± 0.14 | 0.14 ± 0.11 | 0.10 ± 0.10 |
| **FootSesaMed_L** | 0.22 ± 0.12 | 0.18 ± 0.12 | 0.16 ± 0.11 |
| **FootSesaLat_L** | 0.20 ± 0.11 | 0.16 ± 0.11 | 0.14 ± 0.11 |

### C.3 Female SSMs

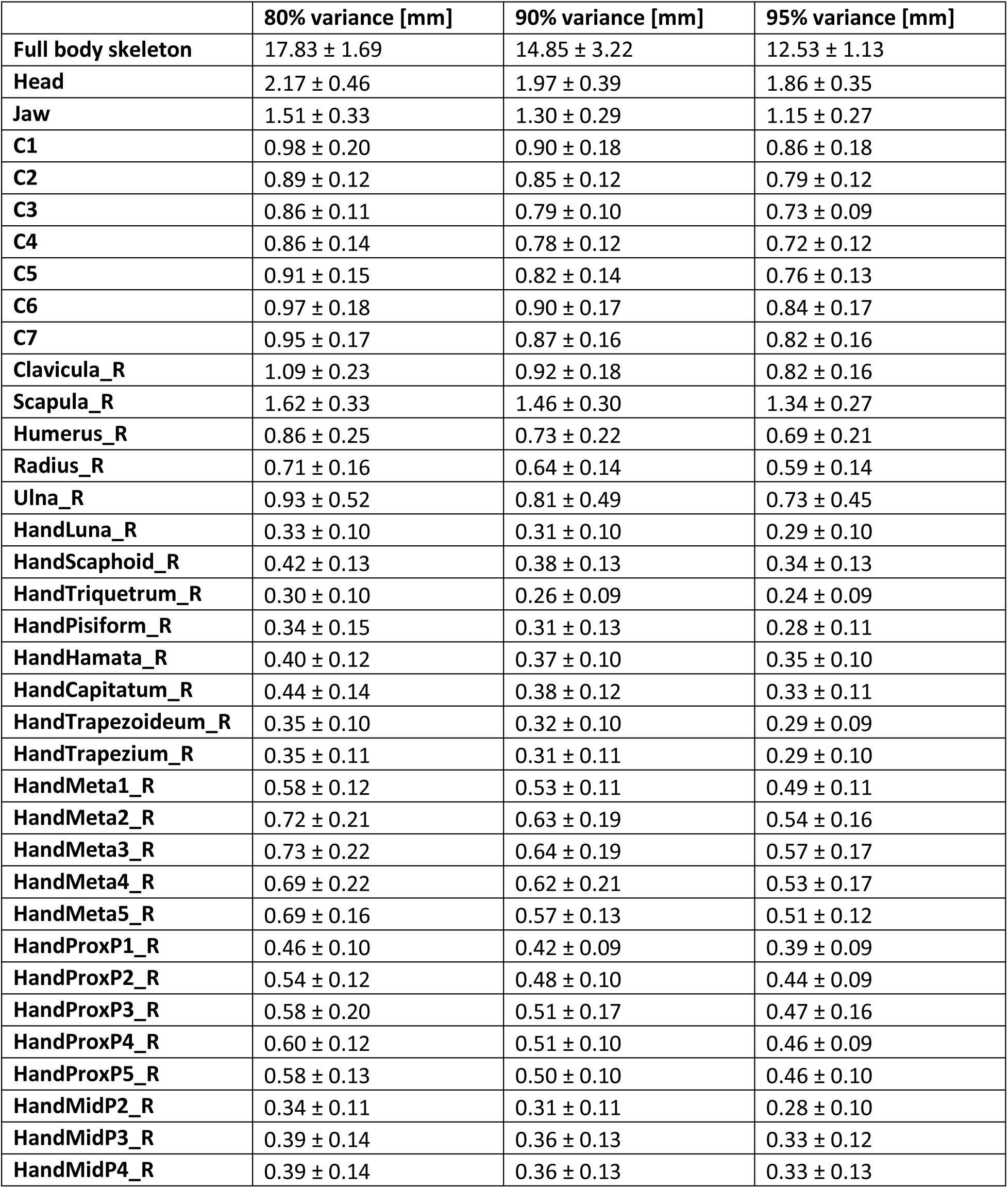
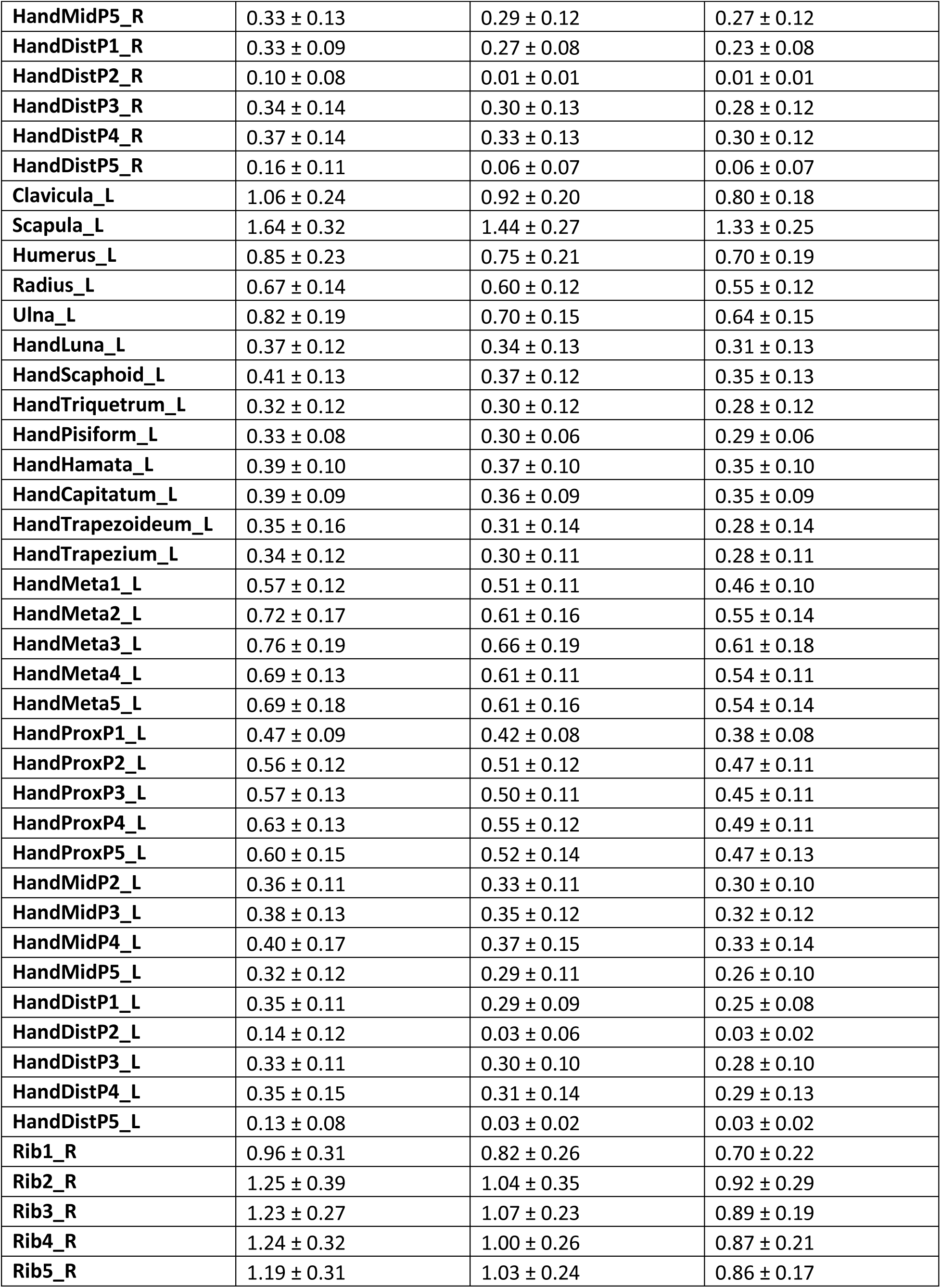
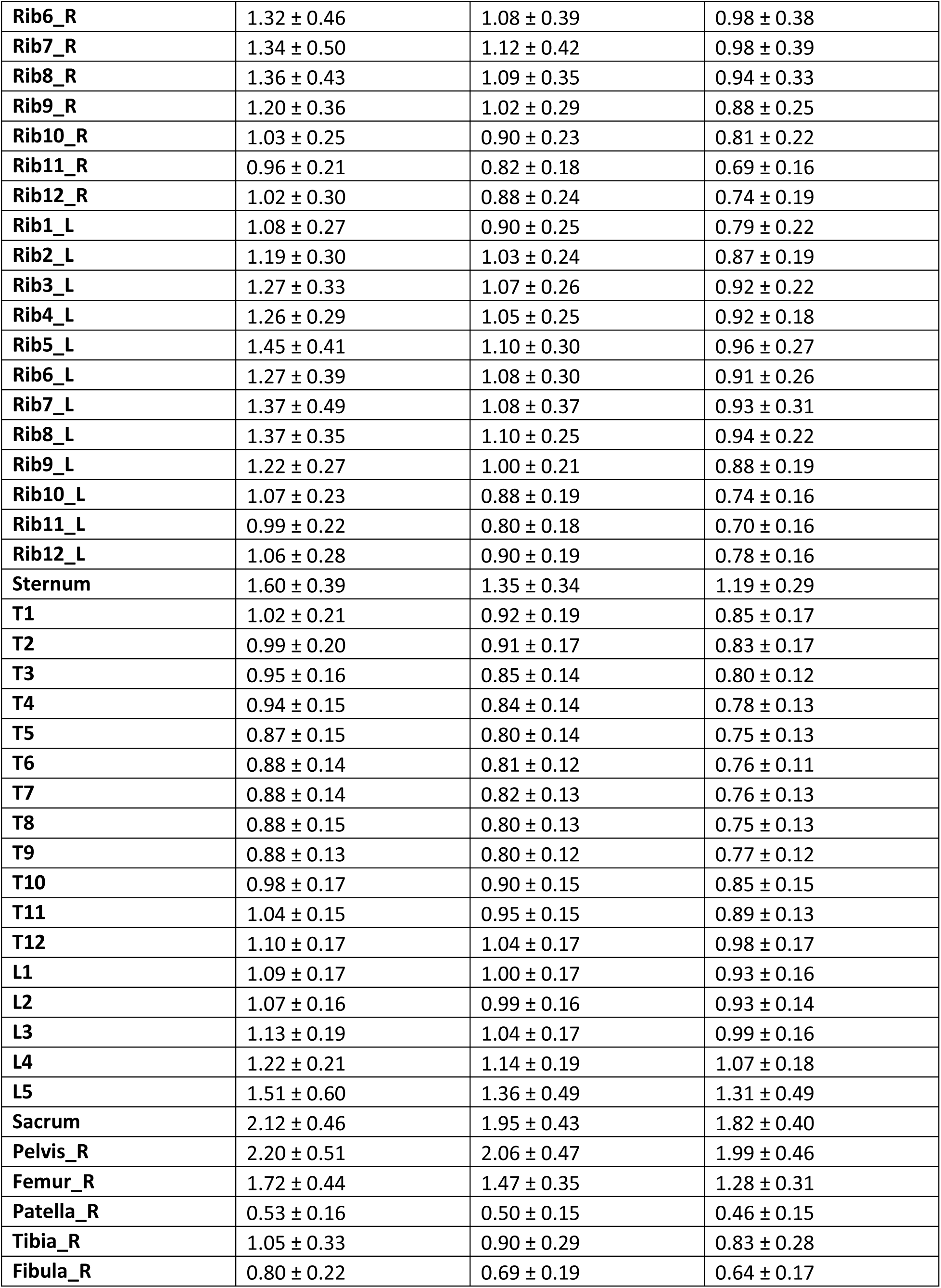
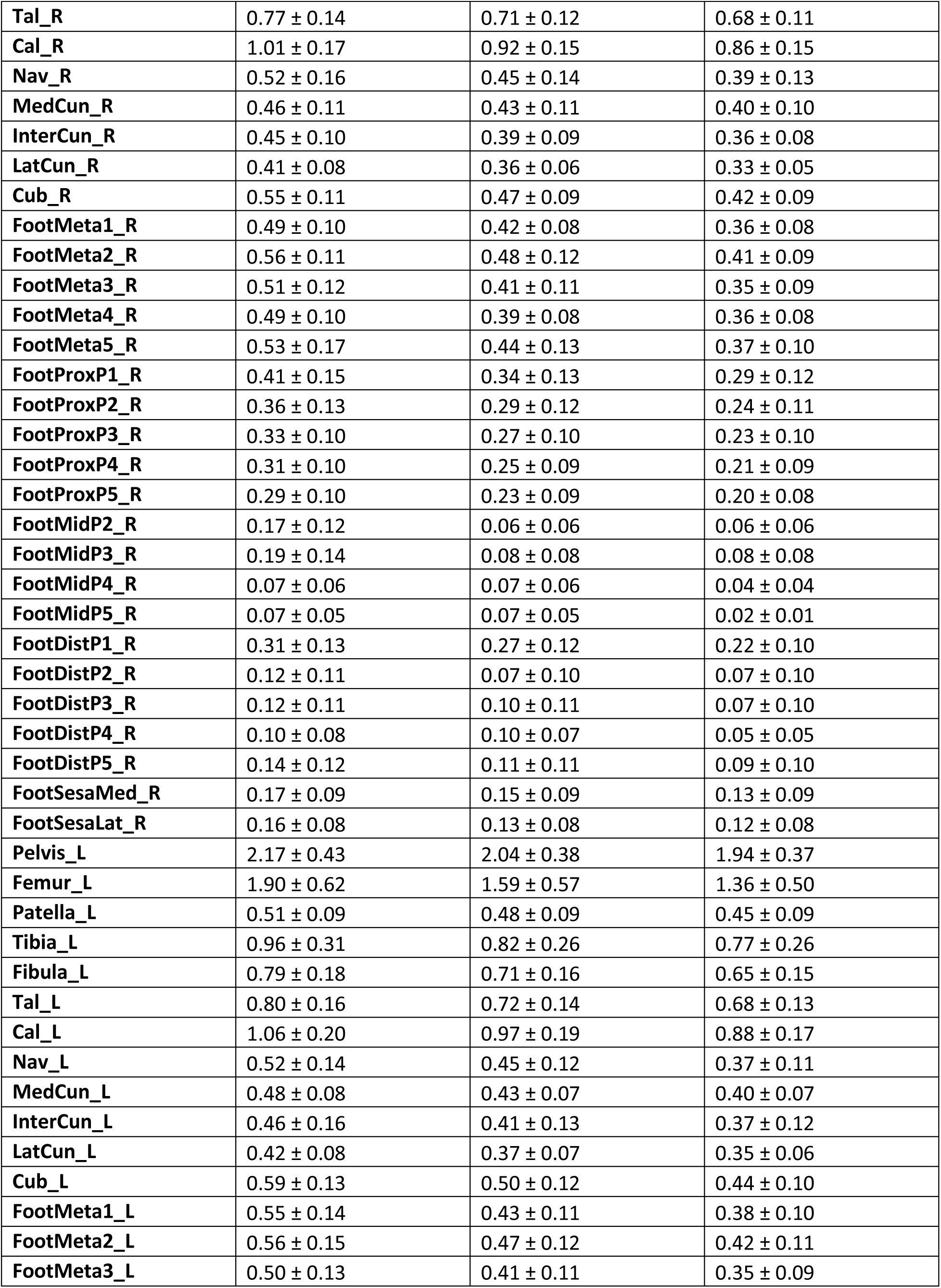
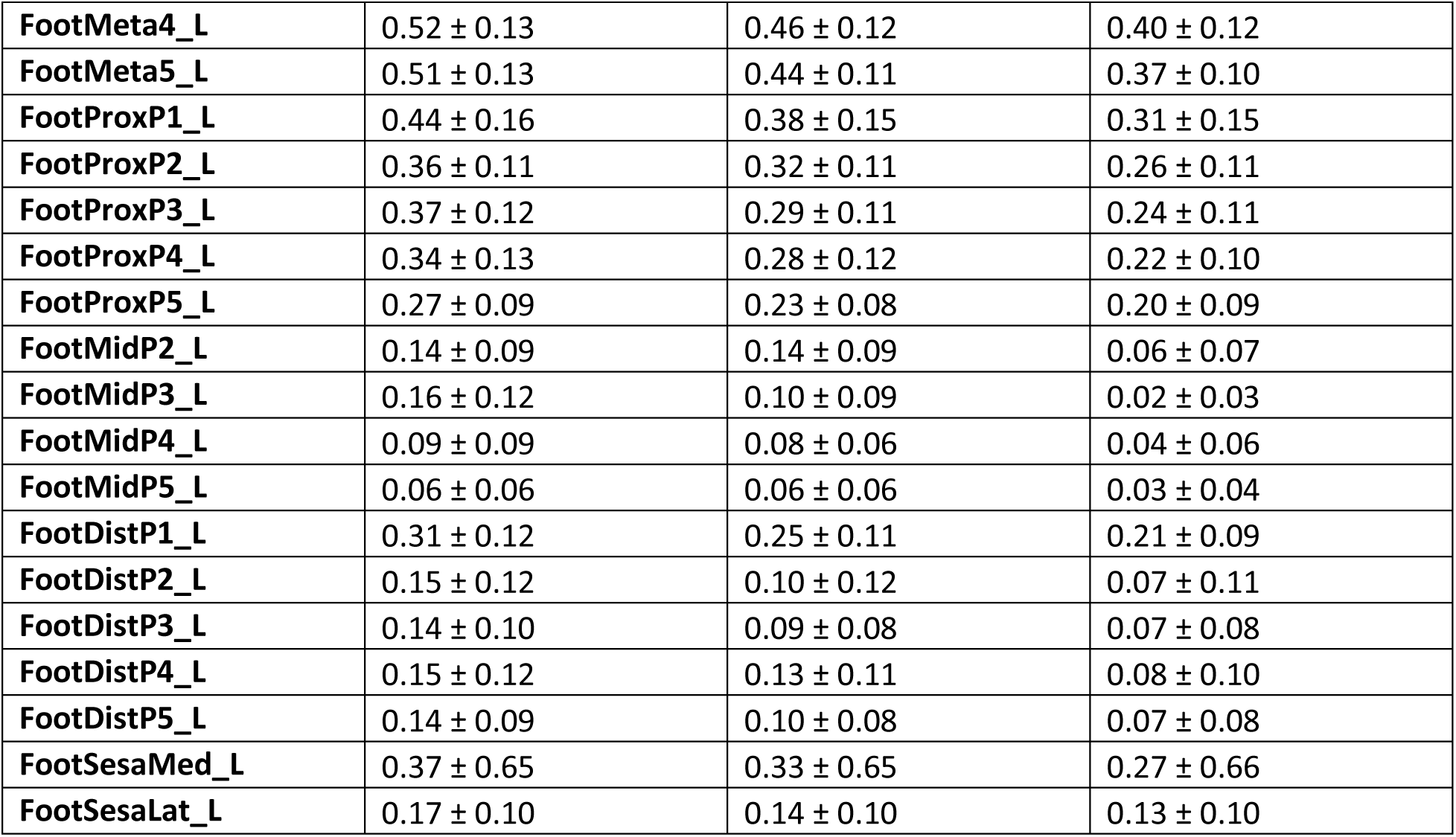

|  | **80% variance [mm]** | **90% variance [mm]** | **95% variance [mm]** |
|---|---|---|---|
| **Full body skeleton** | 17.83 ± 1.69 | 14.85 ± 3.22 | 12.53 ± 1.13 |
| **Head** | 2.17 ± 0.46 | 1.97 ± 0.39 | 1.86 ± 0.35 |
| **Jaw** | 1.51 ± 0.33 | 1.30 ± 0.29 | 1.15 ± 0.27 |
| **C1** | 0.98 ± 0.20 | 0.90 ± 0.18 | 0.86 ± 0.18 |
| **C2** | 0.89 ± 0.12 | 0.85 ± 0.12 | 0.79 ± 0.12 |
| **C3** | 0.86 ± 0.11 | 0.79 ± 0.10 | 0.73 ± 0.09 |
| **C4** | 0.86 ± 0.14 | 0.78 ± 0.12 | 0.72 ± 0.12 |
| **C5** | 0.91 ± 0.15 | 0.82 ± 0.14 | 0.76 ± 0.13 |
| **C6** | 0.97 ± 0.18 | 0.90 ± 0.17 | 0.84 ± 0.17 |
| **C7** | 0.95 ± 0.17 | 0.87 ± 0.16 | 0.82 ± 0.16 |
| **Clavicula_R** | 1.09 ± 0.23 | 0.92 ± 0.18 | 0.82 ± 0.16 |
| **Scapula_R** | 1.62 ± 0.33 | 1.46 ± 0.30 | 1.34 ± 0.27 |
| **Humerus_R** | 0.86 ± 0.25 | 0.73 ± 0.22 | 0.69 ± 0.21 |
| **Radius_R** | 0.71 ± 0.16 | 0.64 ± 0.14 | 0.59 ± 0.14 |
| **Ulna_R** | 0.93 ± 0.52 | 0.81 ± 0.49 | 0.73 ± 0.45 |
| **HandLuna_R** | 0.33 ± 0.10 | 0.31 ± 0.10 | 0.29 ± 0.10 |
| **HandScaphoid_R** | 0.42 ± 0.13 | 0.38 ± 0.13 | 0.34 ± 0.13 |
| **HandTriquetrum_R** | 0.30 ± 0.10 | 0.26 ± 0.09 | 0.24 ± 0.09 |
| **HandPisiform_R** | 0.34 ± 0.15 | 0.31 ± 0.13 | 0.28 ± 0.11 |
| **HandHamata_R** | 0.40 ± 0.12 | 0.37 ± 0.10 | 0.35 ± 0.10 |
| **HandCapitatum_R** | 0.44 ± 0.14 | 0.38 ± 0.12 | 0.33 ± 0.11 |
| **HandTrapezoideum_R** | 0.35 ± 0.10 | 0.32 ± 0.10 | 0.29 ± 0.09 |
| **HandTrapezium_R** | 0.35 ± 0.11 | 0.31 ± 0.11 | 0.29 ± 0.10 |
| **HandMeta1_R** | 0.58 ± 0.12 | 0.53 ± 0.11 | 0.49 ± 0.11 |
| **HandMeta2_R** | 0.72 ± 0.21 | 0.63 ± 0.19 | 0.54 ± 0.16 |
| **HandMeta3_R** | 0.73 ± 0.22 | 0.64 ± 0.19 | 0.57 ± 0.17 |
| **HandMeta4_R** | 0.69 ± 0.22 | 0.62 ± 0.21 | 0.53 ± 0.17 |
| **HandMeta5_R** | 0.69 ± 0.16 | 0.57 ± 0.13 | 0.51 ± 0.12 |
| **HandProxP1_R** | 0.46 ± 0.10 | 0.42 ± 0.09 | 0.39 ± 0.09 |
| **HandProxP2_R** | 0.54 ± 0.12 | 0.48 ± 0.10 | 0.44 ± 0.09 |
| **HandProxP3_R** | 0.58 ± 0.20 | 0.51 ± 0.17 | 0.47 ± 0.16 |
| **HandProxP4_R** | 0.60 ± 0.12 | 0.51 ± 0.10 | 0.46 ± 0.09 |
| **HandProxP5_R** | 0.58 ± 0.13 | 0.50 ± 0.10 | 0.46 ± 0.10 |
| **HandMidP2_R** | 0.34 ± 0.11 | 0.31 ± 0.11 | 0.28 ± 0.10 |
| **HandMidP3_R** | 0.39 ± 0.14 | 0.36 ± 0.13 | 0.33 ± 0.12 |
| **HandMidP4_R** | 0.39 ± 0.14 | 0.36 ± 0.13 | 0.33 ± 0.13 |
| **HandMidP5_R** | 0.33 ± 0.13 | 0.29 ± 0.12 | 0.27 ± 0.12 |
| **HandDistP1_R** | 0.33 ± 0.09 | 0.27 ± 0.08 | 0.23 ± 0.08 |
| **HandDistP2_R** | 0.10 ± 0.08 | 0.01 ± 0.01 | 0.01 ± 0.01 |
| **HandDistP3_R** | 0.34 ± 0.14 | 0.30 ± 0.13 | 0.28 ± 0.12 |
| **HandDistP4_R** | 0.37 ± 0.14 | 0.33 ± 0.13 | 0.30 ± 0.12 |
| **HandDistP5_R** | 0.16 ± 0.11 | 0.06 ± 0.07 | 0.06 ± 0.07 |
| **Clavicula_L** | 1.06 ± 0.24 | 0.92 ± 0.20 | 0.80 ± 0.18 |
| **Scapula_L** | 1.64 ± 0.32 | 1.44 ± 0.27 | 1.33 ± 0.25 |
| **Humerus_L** | 0.85 ± 0.23 | 0.75 ± 0.21 | 0.70 ± 0.19 |
| **Radius_L** | 0.67 ± 0.14 | 0.60 ± 0.12 | 0.55 ± 0.12 |
| **Ulna_L** | 0.82 ± 0.19 | 0.70 ± 0.15 | 0.64 ± 0.15 |
| **HandLuna_L** | 0.37 ± 0.12 | 0.34 ± 0.13 | 0.31 ± 0.13 |
| **HandScaphoid_L** | 0.41 ± 0.13 | 0.37 ± 0.12 | 0.35 ± 0.13 |
| **HandTriquetrum_L** | 0.32 ± 0.12 | 0.30 ± 0.12 | 0.28 ± 0.12 |
| **HandPisiform_L** | 0.33 ± 0.08 | 0.30 ± 0.06 | 0.29 ± 0.06 |
| **HandHamata_L** | 0.39 ± 0.10 | 0.37 ± 0.10 | 0.35 ± 0.10 |
| **HandCapitatum_L** | 0.39 ± 0.09 | 0.36 ± 0.09 | 0.35 ± 0.09 |
| **HandTrapezoideum_L** | 0.35 ± 0.16 | 0.31 ± 0.14 | 0.28 ± 0.14 |
| **HandTrapezium_L** | 0.34 ± 0.12 | 0.30 ± 0.11 | 0.28 ± 0.11 |
| **HandMeta1_L** | 0.57 ± 0.12 | 0.51 ± 0.11 | 0.46 ± 0.10 |
| **HandMeta2_L** | 0.72 ± 0.17 | 0.61 ± 0.16 | 0.55 ± 0.14 |
| **HandMeta3_L** | 0.76 ± 0.19 | 0.66 ± 0.19 | 0.61 ± 0.18 |
| **HandMeta4_L** | 0.69 ± 0.13 | 0.61 ± 0.11 | 0.54 ± 0.11 |
| **HandMeta5_L** | 0.69 ± 0.18 | 0.61 ± 0.16 | 0.54 ± 0.14 |
| **HandProxP1_L** | 0.47 ± 0.09 | 0.42 ± 0.08 | 0.38 ± 0.08 |
| **HandProxP2_L** | 0.56 ± 0.12 | 0.51 ± 0.12 | 0.47 ± 0.11 |
| **HandProxP3_L** | 0.57 ± 0.13 | 0.50 ± 0.11 | 0.45 ± 0.11 |
| **HandProxP4_L** | 0.63 ± 0.13 | 0.55 ± 0.12 | 0.49 ± 0.11 |
| **HandProxP5_L** | 0.60 ± 0.15 | 0.52 ± 0.14 | 0.47 ± 0.13 |
| **HandMidP2_L** | 0.36 ± 0.11 | 0.33 ± 0.11 | 0.30 ± 0.10 |
| **HandMidP3_L** | 0.38 ± 0.13 | 0.35 ± 0.12 | 0.32 ± 0.12 |
| **HandMidP4_L** | 0.40 ± 0.17 | 0.37 ± 0.15 | 0.33 ± 0.14 |
| **HandMidP5_L** | 0.32 ± 0.12 | 0.29 ± 0.11 | 0.26 ± 0.10 |
| **HandDistP1_L** | 0.35 ± 0.11 | 0.29 ± 0.09 | 0.25 ± 0.08 |
| **HandDistP2_L** | 0.14 ± 0.12 | 0.03 ± 0.06 | 0.03 ± 0.02 |
| **HandDistP3_L** | 0.33 ± 0.11 | 0.30 ± 0.10 | 0.28 ± 0.10 |
| **HandDistP4_L** | 0.35 ± 0.15 | 0.31 ± 0.14 | 0.29 ± 0.13 |
| **HandDistP5_L** | 0.13 ± 0.08 | 0.03 ± 0.02 | 0.03 ± 0.02 |
| **Rib1_R** | 0.96 ± 0.31 | 0.82 ± 0.26 | 0.70 ± 0.22 |
| **Rib2_R** | 1.25 ± 0.39 | 1.04 ± 0.35 | 0.92 ± 0.29 |
| **Rib3_R** | 1.23 ± 0.27 | 1.07 ± 0.23 | 0.89 ± 0.19 |
| **Rib4_R** | 1.24 ± 0.32 | 1.00 ± 0.26 | 0.87 ± 0.21 |
| **Rib5_R** | 1.19 ± 0.31 | 1.03 ± 0.24 | 0.86 ± 0.17 |
| **Rib6_R** | 1.32 ± 0.46 | 1.08 ± 0.39 | 0.98 ± 0.38 |
| **Rib7_R** | 1.34 ± 0.50 | 1.12 ± 0.42 | 0.98 ± 0.39 |
| **Rib8_R** | 1.36 ± 0.43 | 1.09 ± 0.35 | 0.94 ± 0.33 |
| **Rib9_R** | 1.20 ± 0.36 | 1.02 ± 0.29 | 0.88 ± 0.25 |
| **Rib10_R** | 1.03 ± 0.25 | 0.90 ± 0.23 | 0.81 ± 0.22 |
| **Rib11_R** | 0.96 ± 0.21 | 0.82 ± 0.18 | 0.69 ± 0.16 |
| **Rib12_R** | 1.02 ± 0.30 | 0.88 ± 0.24 | 0.74 ± 0.19 |
| **Rib1_L** | 1.08 ± 0.27 | 0.90 ± 0.25 | 0.79 ± 0.22 |
| **Rib2_L** | 1.19 ± 0.30 | 1.03 ± 0.24 | 0.87 ± 0.19 |
| **Rib3_L** | 1.27 ± 0.33 | 1.07 ± 0.26 | 0.92 ± 0.22 |
| **Rib4_L** | 1.26 ± 0.29 | 1.05 ± 0.25 | 0.92 ± 0.18 |
| **Rib5_L** | 1.45 ± 0.41 | 1.10 ± 0.30 | 0.96 ± 0.27 |
| **Rib6_L** | 1.27 ± 0.39 | 1.08 ± 0.30 | 0.91 ± 0.26 |
| **Rib7_L** | 1.37 ± 0.49 | 1.08 ± 0.37 | 0.93 ± 0.31 |
| **Rib8_L** | 1.37 ± 0.35 | 1.10 ± 0.25 | 0.94 ± 0.22 |
| **Rib9_L** | 1.22 ± 0.27 | 1.00 ± 0.21 | 0.88 ± 0.19 |
| **Rib10_L** | 1.07 ± 0.23 | 0.88 ± 0.19 | 0.74 ± 0.16 |
| **Rib11_L** | 0.99 ± 0.22 | 0.80 ± 0.18 | 0.70 ± 0.16 |
| **Rib12_L** | 1.06 ± 0.28 | 0.90 ± 0.19 | 0.78 ± 0.16 |
| **Sternum** | 1.60 ± 0.39 | 1.35 ± 0.34 | 1.19 ± 0.29 |
| **T1** | 1.02 ± 0.21 | 0.92 ± 0.19 | 0.85 ± 0.17 |
| **T2** | 0.99 ± 0.20 | 0.91 ± 0.17 | 0.83 ± 0.17 |
| **T3** | 0.95 ± 0.16 | 0.85 ± 0.14 | 0.80 ± 0.12 |
| **T4** | 0.94 ± 0.15 | 0.84 ± 0.14 | 0.78 ± 0.13 |
| **T5** | 0.87 ± 0.15 | 0.80 ± 0.14 | 0.75 ± 0.13 |
| **T6** | 0.88 ± 0.14 | 0.81 ± 0.12 | 0.76 ± 0.11 |
| **T7** | 0.88 ± 0.14 | 0.82 ± 0.13 | 0.76 ± 0.13 |
| **T8** | 0.88 ± 0.15 | 0.80 ± 0.13 | 0.75 ± 0.13 |
| **T9** | 0.88 ± 0.13 | 0.80 ± 0.12 | 0.77 ± 0.12 |
| **T10** | 0.98 ± 0.17 | 0.90 ± 0.15 | 0.85 ± 0.15 |
| **T11** | 1.04 ± 0.15 | 0.95 ± 0.15 | 0.89 ± 0.13 |
| **T12** | 1.10 ± 0.17 | 1.04 ± 0.17 | 0.98 ± 0.17 |
| **L1** | 1.09 ± 0.17 | 1.00 ± 0.17 | 0.93 ± 0.16 |
| **L2** | 1.07 ± 0.16 | 0.99 ± 0.16 | 0.93 ± 0.14 |
| **L3** | 1.13 ± 0.19 | 1.04 ± 0.17 | 0.99 ± 0.16 |
| **L4** | 1.22 ± 0.21 | 1.14 ± 0.19 | 1.07 ± 0.18 |
| **L5** | 1.51 ± 0.60 | 1.36 ± 0.49 | 1.31 ± 0.49 |
| **Sacrum** | 2.12 ± 0.46 | 1.95 ± 0.43 | 1.82 ± 0.40 |
| **Pelvis_R** | 2.20 ± 0.51 | 2.06 ± 0.47 | 1.99 ± 0.46 |
| **Femur_R** | 1.72 ± 0.44 | 1.47 ± 0.35 | 1.28 ± 0.31 |
| **Patella_R** | 0.53 ± 0.16 | 0.50 ± 0.15 | 0.46 ± 0.15 |
| **Tibia_R** | 1.05 ± 0.33 | 0.90 ± 0.29 | 0.83 ± 0.28 |
| **Fibula_R** | 0.80 ± 0.22 | 0.69 ± 0.19 | 0.64 ± 0.17 |
| **Tal_R** | 0.77 ± 0.14 | 0.71 ± 0.12 | 0.68 ± 0.11 |
| **Cal_R** | 1.01 ± 0.17 | 0.92 ± 0.15 | 0.86 ± 0.15 |
| **Nav_R** | 0.52 ± 0.16 | 0.45 ± 0.14 | 0.39 ± 0.13 |
| **MedCun_R** | 0.46 ± 0.11 | 0.43 ± 0.11 | 0.40 ± 0.10 |
| **InterCun_R** | 0.45 ± 0.10 | 0.39 ± 0.09 | 0.36 ± 0.08 |
| **LatCun_R** | 0.41 ± 0.08 | 0.36 ± 0.06 | 0.33 ± 0.05 |
| **Cub_R** | 0.55 ± 0.11 | 0.47 ± 0.09 | 0.42 ± 0.09 |
| **FootMeta1_R** | 0.49 ± 0.10 | 0.42 ± 0.08 | 0.36 ± 0.08 |
| **FootMeta2_R** | 0.56 ± 0.11 | 0.48 ± 0.12 | 0.41 ± 0.09 |
| **FootMeta3_R** | 0.51 ± 0.12 | 0.41 ± 0.11 | 0.35 ± 0.09 |
| **FootMeta4_R** | 0.49 ± 0.10 | 0.39 ± 0.08 | 0.36 ± 0.08 |
| **FootMeta5_R** | 0.53 ± 0.17 | 0.44 ± 0.13 | 0.37 ± 0.10 |
| **FootProxP1_R** | 0.41 ± 0.15 | 0.34 ± 0.13 | 0.29 ± 0.12 |
| **FootProxP2_R** | 0.36 ± 0.13 | 0.29 ± 0.12 | 0.24 ± 0.11 |
| **FootProxP3_R** | 0.33 ± 0.10 | 0.27 ± 0.10 | 0.23 ± 0.10 |
| **FootProxP4_R** | 0.31 ± 0.10 | 0.25 ± 0.09 | 0.21 ± 0.09 |
| **FootProxP5_R** | 0.29 ± 0.10 | 0.23 ± 0.09 | 0.20 ± 0.08 |
| **FootMidP2_R** | 0.17 ± 0.12 | 0.06 ± 0.06 | 0.06 ± 0.06 |
| **FootMidP3_R** | 0.19 ± 0.14 | 0.08 ± 0.08 | 0.08 ± 0.08 |
| **FootMidP4_R** | 0.07 ± 0.06 | 0.07 ± 0.06 | 0.04 ± 0.04 |
| **FootMidP5_R** | 0.07 ± 0.05 | 0.07 ± 0.05 | 0.02 ± 0.01 |
| **FootDistP1_R** | 0.31 ± 0.13 | 0.27 ± 0.12 | 0.22 ± 0.10 |
| **FootDistP2_R** | 0.12 ± 0.11 | 0.07 ± 0.10 | 0.07 ± 0.10 |
| **FootDistP3_R** | 0.12 ± 0.11 | 0.10 ± 0.11 | 0.07 ± 0.10 |
| **FootDistP4_R** | 0.10 ± 0.08 | 0.10 ± 0.07 | 0.05 ± 0.05 |
| **FootDistP5_R** | 0.14 ± 0.12 | 0.11 ± 0.11 | 0.09 ± 0.10 |
| **FootSesaMed_R** | 0.17 ± 0.09 | 0.15 ± 0.09 | 0.13 ± 0.09 |
| **FootSesaLat_R** | 0.16 ± 0.08 | 0.13 ± 0.08 | 0.12 ± 0.08 |
| **Pelvis_L** | 2.17 ± 0.43 | 2.04 ± 0.38 | 1.94 ± 0.37 |
| **Femur_L** | 1.90 ± 0.62 | 1.59 ± 0.57 | 1.36 ± 0.50 |
| **Patella_L** | 0.51 ± 0.09 | 0.48 ± 0.09 | 0.45 ± 0.09 |
| **Tibia_L** | 0.96 ± 0.31 | 0.82 ± 0.26 | 0.77 ± 0.26 |
| **Fibula_L** | 0.79 ± 0.18 | 0.71 ± 0.16 | 0.65 ± 0.15 |
| **Tal_L** | 0.80 ± 0.16 | 0.72 ± 0.14 | 0.68 ± 0.13 |
| **Cal_L** | 1.06 ± 0.20 | 0.97 ± 0.19 | 0.88 ± 0.17 |
| **Nav_L** | 0.52 ± 0.14 | 0.45 ± 0.12 | 0.37 ± 0.11 |
| **MedCun_L** | 0.48 ± 0.08 | 0.43 ± 0.07 | 0.40 ± 0.07 |
| **InterCun_L** | 0.46 ± 0.16 | 0.41 ± 0.13 | 0.37 ± 0.12 |
| **LatCun_L** | 0.42 ± 0.08 | 0.37 ± 0.07 | 0.35 ± 0.06 |
| **Cub_L** | 0.59 ± 0.13 | 0.50 ± 0.12 | 0.44 ± 0.10 |
| **FootMeta1_L** | 0.55 ± 0.14 | 0.43 ± 0.11 | 0.38 ± 0.10 |
| **FootMeta2_L** | 0.56 ± 0.15 | 0.47 ± 0.12 | 0.42 ± 0.11 |
| **FootMeta3_L** | 0.50 ± 0.13 | 0.41 ± 0.11 | 0.35 ± 0.09 |
| **FootMeta4_L** | 0.52 ± 0.13 | 0.46 ± 0.12 | 0.40 ± 0.12 |
| **FootMeta5_L** | 0.51 ± 0.13 | 0.44 ± 0.11 | 0.37 ± 0.10 |
| **FootProxP1_L** | 0.44 ± 0.16 | 0.38 ± 0.15 | 0.31 ± 0.15 |
| **FootProxP2_L** | 0.36 ± 0.11 | 0.32 ± 0.11 | 0.26 ± 0.11 |
| **FootProxP3_L** | 0.37 ± 0.12 | 0.29 ± 0.11 | 0.24 ± 0.11 |
| **FootProxP4_L** | 0.34 ± 0.13 | 0.28 ± 0.12 | 0.22 ± 0.10 |
| **FootProxP5_L** | 0.27 ± 0.09 | 0.23 ± 0.08 | 0.20 ± 0.09 |
| **FootMidP2_L** | 0.14 ± 0.09 | 0.14 ± 0.09 | 0.06 ± 0.07 |
| **FootMidP3_L** | 0.16 ± 0.12 | 0.10 ± 0.09 | 0.02 ± 0.03 |
| **FootMidP4_L** | 0.09 ± 0.09 | 0.08 ± 0.06 | 0.04 ± 0.06 |
| **FootMidP5_L** | 0.06 ± 0.06 | 0.06 ± 0.06 | 0.03 ± 0.04 |
| **FootDistP1_L** | 0.31 ± 0.12 | 0.25 ± 0.11 | 0.21 ± 0.09 |
| **FootDistP2_L** | 0.15 ± 0.12 | 0.10 ± 0.12 | 0.07 ± 0.11 |
| **FootDistP3_L** | 0.14 ± 0.10 | 0.09 ± 0.08 | 0.07 ± 0.08 |
| **FootDistP4_L** | 0.15 ± 0.12 | 0.13 ± 0.11 | 0.08 ± 0.10 |
| **FootDistP5_L** | 0.14 ± 0.09 | 0.10 ± 0.08 | 0.07 ± 0.08 |
| **FootSesaMed_L** | 0.37 ± 0.65 | 0.33 ± 0.65 | 0.27 ± 0.66 |
| **FootSesaLat_L** | 0.17 ± 0.10 | 0.14 ± 0.10 | 0.13 ± 0.10 |

## Notes

https://zenodo.org/records/23592083

### Competing Interest Statement

The authors have declared no competing interest.

